# Robust interpretation of dye-dilution assays for assessing cell proliferation

**DOI:** 10.64898/2026.12.22.773668

**Authors:** Christiaan H. van Dorp, Hanane Touil, Jodie Chandler, Yaakov Stern, Philip L. De Jager, Benedict Seddon, Andrew J. Yates

**Affiliations:** Department of Pathology and Cell Biology, Columbia University Irving Medical Center, New York, NY 10032, USA; Neurology Department, Cedars-Sinai, Los Angeles, CA 90069, USA; Center for Translational & Computational Neuroimmunology, Department of Neurology, Columbia University Irving Medical Center, New York, NY 10032, USA; Institute of Immunity and Transplantation, Division of Infection and Immunity, UCL, Royal Free Hospital, Rowland Hill Street, London, United Kingdom; Division of Cognitive Neuroscience, Department of Neurology, Columbia University Irving Medical Center, New York, NY 10032, USA; Columbia Multiple Sclerosis Center, Department of Neurology, Columbia University Irving Medical Center, New York, NY 10032, USA

## Abstract

We present a method for reliably extracting the proliferative history of cell populations from dye-dilution assays using, for example, CFSE or CTV. We use hierarchical Gaussian mixture models fit to single-cell flow cytometry data using stochastic variational inference. This method can reconstruct division information from noisy fluorescence profiles and yields measures of uncertainty in the frequencies of cells within each generation. Our approach also utilizes information from batches of data from related experiments, and deals with the accumulation of cells that have divided extensively and have fluorescence levels close to or at background levels. We apply our method to data from proliferation assays using blood-derived CD4 and CD8 T cells from a cohort of healthy human donors. We then calibrate a division-reporter mouse model in which cells heritably express a fluorescent protein with a small but unknown probability per division, allowing one to measure levels of proliferation beyond the limits of dye-dilution approaches.

## Introduction

A common assay for quantifying cell proliferation involves staining with an inert fluorescent dye such as Carboxyfluorescein succinimidyl ester (CFSE) or Cell Trace Violet (CTV) (Lyons and Parish, 1994, Ueckert *et al*., 1997, Lyons, 1999, 2000, Wallace *et al*., 2008, Quah and Parish, 2012). As the cells divide, dye is partitioned between daughter cells in successive generations. The fluorescence profile within a cell population, measured with flow cytometry, contains information regarding the distribution of divisions it has undergone. Since the dye is diluted approximately two-fold with each division, one expects the profile to be a series of peaks roughly equally spaced on a logarithmic scale (Fig 1A). Typically 7-8 but up to 10 divisions can be detected before dye content becomes indistinguishable from autofluorescence levels. Highly divided cells then accumulate in a single label-negative population.

**Figure 1:**
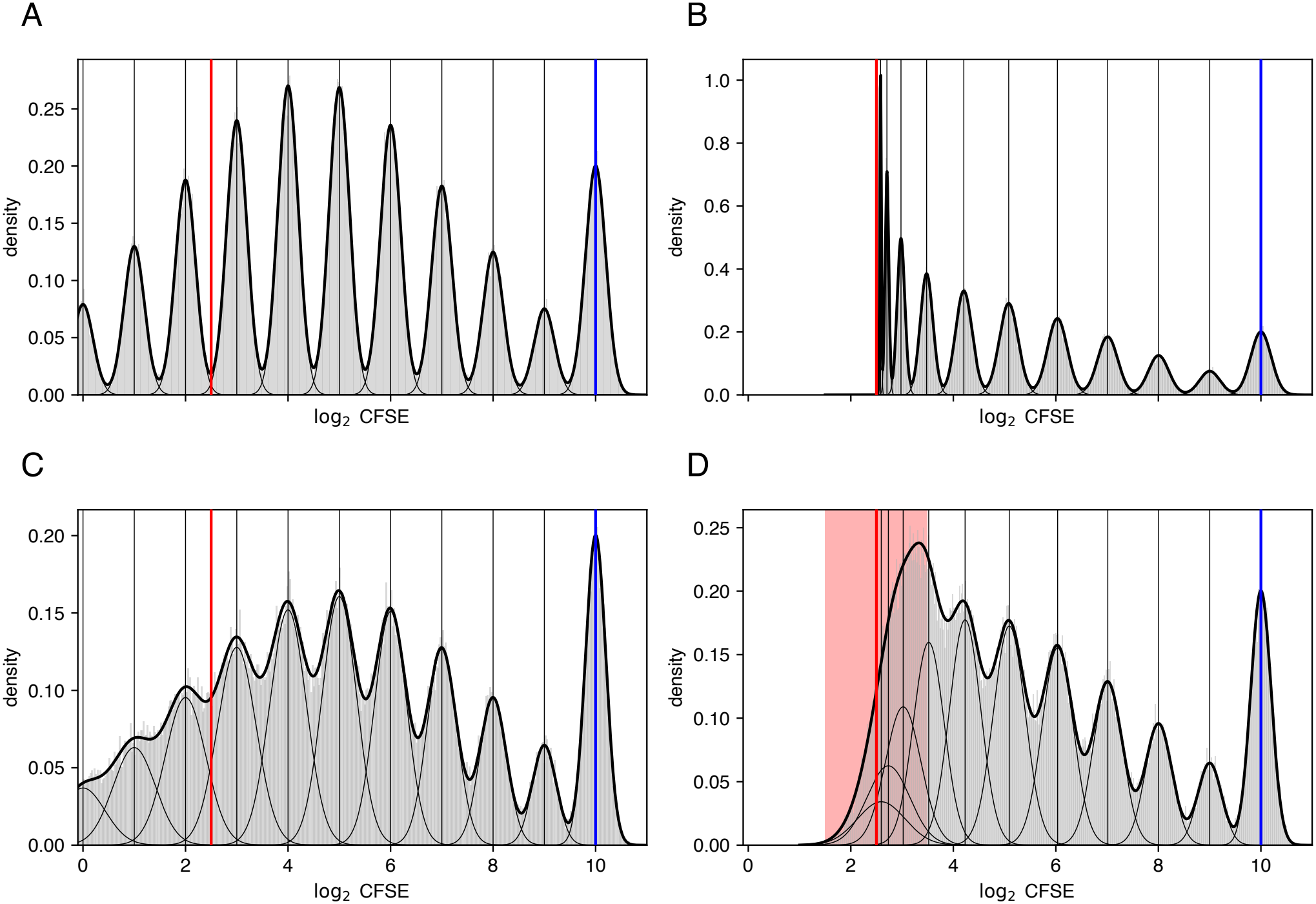
Features of CFSE profiles. **A.** Undivided cells correspond to the right-most peak in fluorescence intensity (blue vertical line). Each division leads to a ≈ 2 fold decrease in intensity. Idealised dynamic range ignoring the effect of autofluorescence (indicated by the red vertical line). **B**. Background fluorescence results in a lower bound of intensity levels and “crowding” of intensity peaks among highly-divided cells. **C**. Unequal distribution of CFSE between daughter cells leads to an increase in the width of fluorescence peaks making them harder to delineate as the division number increases. **D**. Background noise leads to further loss of identifiability of individual intensity peaks, particularly at larger division numbers. The red region indicates the 2.5 to 97.5 percentiles of the background fluorescence.

This assay has been used across the biological sciences for more than 30 years, and particularly extensively in immunology to study lymphocyte proliferation. A snapshot of the generational structure of a population can yield basic readouts such as the proportion that divided at all within a time interval (Liu *et al*., 2006), or the mean number of divisions cells underwent (Roostaei *et al*., 2026). However, a great number of studies have addressed the possibility and challenges of using dye-dilution assays to infer cellular dynamics in more detail. For example, time-series of CFSE profiles have been used to quantify distributions of times to first division and subsequent interdivision times (Gett and Hodgkin, 2000, Deenick *et al*., 2003, Lee *et al*., 2009), and to estimate rates of homeostatic self-renewal (Yates *et al*., 2008, Choo *et al*., 2010). In conjunction with more explicit dynamical models, these time-series can yield parameters governing progression through stages of the cell cycle, death rates, and variation in the propensities of these processes with division history (Yates *et al*., 2007, Belluccini *et al*., 2022). For an extensive review, see De Boer and Perelson (2013). By co-staining for other cell surface markers or nuclear proteins, one can also use dye-dilution to explore the relationships between division and differentiation (Hasbold *et al*., 1999, Chan *et al*., 2010, Hogan *et al*., 2013).

Collectively these studies have been invaluable for building a quantitative understanding of lymphocyte behaviour, but they hinge on reliable estimates of the proportions of cells within each division or generation number. Under some conditions one can distinguish the peaks clearly and, guided by the assumption of equal logarithmic spacing, gate each generation by eye. Many flow cytometry analysis tools, such as the *floFit* package in *R* (Rambaldi *et al*., 2014), offer degrees of automation of this process. However manual, supervised, or automatic gating can be imprecise. Fluorescence compensation can introduce artifacts, including non-uniform peak spacing, particularly at high division numbers (Fig 1B). Peak widths may also vary, and they commonly overlap to differing degrees (Fig 1C and D). The latter phenomena arise in part because staining of the original parent population is not uniform, and partitioning of dye between daughter cells is unequal (Bocharov *et al*., 2013). The distribution of fluorescence intensities is also influenced by cells’ sizes and their positions within the cell cycle (Fedr *et al*., 2023). Peak occupancies can also be low, and their positions uncertain, if the parent cell sample is small or the majority of cells cluster around a restricted set of division numbers. (Hereafter we use ‘generation’ and ‘division number’ interchangeably.)

Some studies have quantified uncertainty in the occupancy of CFSE peaks by modeling the noise deriving from stochasticity in proliferation, using discrete-time and continuous-time multi-type branching processes (Yates *et al*., 2007, Leon *et al*., 2004). However such inferences will be model-dependent, and at typical cell numbers the contributions of process noise to variation between samples may be less important than other sources of experimental noise. It would therefore be useful to have a more flexible method of deriving generational structure, and its associated uncertainties, by taking raw fluorescence profiles at face value and remaining agnostic about the dynamic processes that generated them.

## Methods

### CFSE proliferation assays

For testing the method we used data from CFSE proliferation assays performed on CD4 and CD8 T cells isolated from peripheral blood mononuclear cell (PBMC) samples from 21 participants in the RANN (Reference Ability Neural Network, IRB number: AAAI2752) study, aged between 35 – 84 years, of which 13 female, and 8 male. All participants provided informed written consent using protocols approved by Columbia University’s institutional ethics review board.

#### PBMC sample processing

Briefly, PBMC were cryopreserved for up to 3 years using strict standard procedures (SOPs) developed and validated by the Center of Translational and Computational Neuroimmunology at Columbia University Medical Center, and as previously described (Touil *et al*., 2018, 2024) using density centrifugation and Lymphoprep (STEM Cell Technologies, Canada). Samples were retrieved from the liquid nitrogen tank and transported to the water bath in dry ice. PBMC vials were thawed in the 37°C water bath for 1-2 minutes, and resuspended in warm RPMI1640 media. Samples were thawed in batches with a sex distribution of approximately 60% females and 40% males, reflecting the overall cohort composition. Samples were washed by centrifugation for 12 minutes at 1200 rpm at room temperature (RT). Cell viability was assessed using automated cell counters at Nexcelom (Nexcelom, Bioscience) with acridine orange and propidium (AOPI) viability dye (Nexcelom, Bioscience). Sample viability was confirmed using the fixable viability dye as per manufacturer recommendations (LIVE/DEAD Aqua Cell stain kit, Thermofischer Scientific) and measured using flow cytometry (BD LSR II, BD Biosciences) and cells with viability below 70% were excluded from further analysis.

#### CFSE proliferation assay

We isolated CD3^+^ T cells from the thawed PBMC suspension using positive selection with magnetic activated cell sorting (MACS) (Miltenyi Biotec). PBMCs were incubated with microbeads decorated with anti-CD3 for 15 minutes at 4^*°*^ C, then washed at 1500rpm for 8 minutes, passed through magnetic columns (Miltenyi Biotec), washed three times with 3mL of ice-cold PBS supplemented with 0.1% EDTA and 1% BSA. Finally, CD3^+^ T cells were eluted and counted. Freshly isolated T cells were stained using CFSE dye (CellTrace CFSE Cell proliferation Kit, Thermo Scientific) in warm media for 10 minutes in a 37°C water bath, then washed for 12 minutes at 1200rpm at room temperature. Using U-shaped 96 well plates (ThermoFisher scientific, USA), we seeded CD3^+^ T cells at a density of 10^6^/mL and activated them with 1 µg/mL of soluble anti-CD3 (OKT3) and and anti-CD28 (CD8.2) monoclonal antibodies (eBioscience, USA) for 5 days in culture. Negative controls included cultured T cells without activation and cultured T cells without CFSE dye. T cells were harvested and washed at 12000rpm for 12 minutes at 4°C and stained using a T cell surface flow cytometry panel including CD3, CD4 and CD8 as well as a viability marker, and analyzed by flow cytometry (BD LSR II, BD Biosciences).

### Influenza A virus induced in vivo T cell proliferation assay

The *Mki67*^*tm1*.*1(cre/ERT2)Bsed*^ B6.129X1-*Gt(ROSA)26Sor*^*tm1(EYFP)Cos*^/J has been describe previously (Lukas *et al*., 2023). Briefly, this strain is homozygous at both alleles, and comprises a modified Mki67 locus expressing a Ki67-mCherry fusion protein, and CreERT2 constructs, and a YFP Cre reporter construct expressed from the Rosa26 locus (Srinivas *et al*., 2001). Here, we refer to the strain as Ki67-CNTR. Ki67-CNTR mice wre primed with influenza A strain virus (IAV) (5HAU/mouse) by intravenous injection. Seven days later, splenocytes were recovered, labelled with cell trace violet cell dye (Thermo Fisher Scientific, cat. no. V35004) according to manufacturers instructions, and transferred (2 × 10^7^ per recipient) to congenic B6.SJL-*Ptprc*^*a*^ *Pepc*^*b*^/BoyJ hosts together with a further challenge of IAV by i.v. route. Tamoxifen (Sigma) was diluted to 20mg/mL in corn oil (Fisher Scientific) and 100*µ*l (2mg) was administered to mice via oral feeding on days 1,2,3,4,5. Seven days later, host splenocytes are recovered and analyse by flow cytometry for expression of CD25 (BUV395), Viability (LIVE/DEAD Blue)(ThermoFisher), CD62L (BUV737), CD45.1 (BUV805), CTV (Cell Trace Violet), CD8α (BV570), CD4 (BV711), CD3 (BV785), YFP flouresence, TCRβ (PerCP-Cy5.5)(Cambridge Bioscience), mCherry fluorescence, CD45.2 (Alexa Fluor 700), CD44 (APC-eFluor 780)(eBioscience). (all mAb BioLegend unless otherwise specified). Cells were fixed for 20 minutes with IC fix (Invitrogen) and washed twice in FACS buffer (PBS + 0.1% BSA). Flow cytometric analysis was performed on a Cytek Aurora spectral flow cytometer and analysed using FlowJo software (Treestar). Data were electronically gated for live (FSc vs SSc), singlets (FSc-H vs FSc-A), CD4+ TCR+ (TCR vs CD4), donor (CD45.1 v CD45.2), non-treg (CD25-ve), naive vs memory (CD62L vs CD44). All mouse experiments were performed in accordance with UK Home Office regulations, project license number PP2330953.

### Mixture models that account for background fluorescence and asymmetric division

Here we develop a Gaussian mixture model that can be fit to CFSE, CTV, or similar data, and that gracefully takes autofluorescence effects into account. For low division numbers (high dye concentration) the effect of the background is negligible, but for higher division numbers, the spacing and width of fluorescence peaks gets distorted. Here we derive a simple mathematical model to describe this distortion in terms of a small number of parameters that can be either inferred from data, equipped with informative prior distribution, or both.

#### Accounting for background fluorescence

Let *x* denote the log CFSE intensity of a single cell observed by flow cytometry. The observed value *e*^*x*^ is the sum of background fluorescence *e*^*b*^ and fluorescence due to the CFSE concentration in the cell *e*^*z*^. Therefore the logarithm of observed value *x* is given by

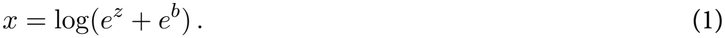

If we condition on a fixed division number, we may assume that both *z* and *b* have a normal distribution

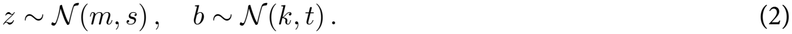

In principle, this allows us to derive a distribution for *x*, but this distribution is not tractable in practice. Therefore, we approximated the distribution of *x* with a Gaussian, and derived equations for the location and scale parameters *µ* and *σ* in terms of *m, s, k*, and *t*.

To derive the equations for *µ* and *σ*, we used a two-variable, second-order Taylor expansion around (*z, b*) = (*m, k*):

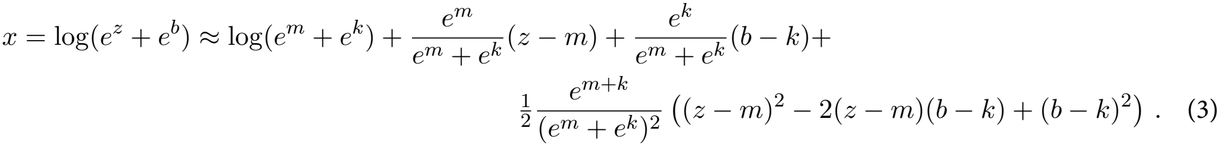

Ignoring higher-order terms, we get the following approximation for the expectation

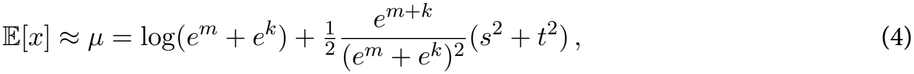

where we make the assumption that *z* and *b* are independent. Similarly, we can approximate the variance as follows:

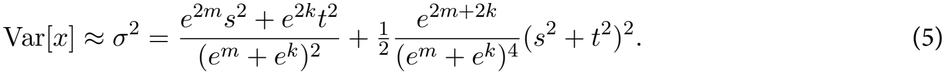

See Supplemental Information for a detailed derivation. Fig S1. shows a validation of these approximations using Monte Carlo simulations.

#### Modelling the effect of unequal division

When a cell divides, the partitioning of dye between the two daughter cells is not exactly even. We expect this process to increase the variance of dye fluorescence within peaks as division number increases. To model this diffusion process, we make the standard deviation *s*_*d*_ of the *d*-th mixture component (prior to background correction) dependent on the division number *d*

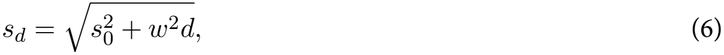

where the parameter *w ≥* 0 determines the effect of unequal division. We justify this choice for *s*_*d*_ with a Taylor approximation in Supplemental Information.

For the location parameter *m*_*d*_ of the *d*-th division peak, we may neglect diffusion effects when *w* is small, and simply get *m*_*d*_ = *m*_0_ + *hd*. We expect 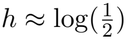 as division halves the dye concentration (on average).

#### Adjusting for skewness of background fluorescence

To anchor the distribution of background fluorescence we fit a Gaussian with mean *k* and standard deviation *t*. However, we found that low fluorescence values are significantly left-skewed. Not accounting for this skewness leads to inflated estimates of *t*. Parameters of skewed modifications of the Gaussian, such as the skew-normal distribution, do not easily translate to required parameter estimates *m* and *t* required for the transformations in Eqn 4 and 5. Therefore, we used a transformed Gaussian defined as follows. Consider the transformation *f*_*a*_ : R *→* R defined by

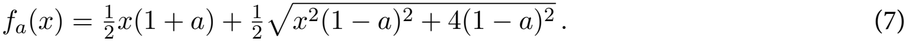

For *a ∈* (0, 1], the map *f*_*a*_ is bijective (with a simple closed-form inverse) and differentiable everywhere, and *f*_*a*_(*x*) ~ *x* for *x → ∞*, while *f*_*a*_(*x*) *~ ax* for *x → −∞*. Next, define the probability density function *ψ*_*a*_(*x*)

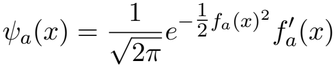

where 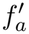 is the first derivative of *f*_*a*_ with respect to *x*. For positive values of *x*, the PDF *ψ*_*a*_(*x*) largely resembles a standard normal distribution, while for negative *x* values, *ψ*_*a*_(*x*) is more “stretched out”, to an extent controlled by the choice of *a* (see Fig S2). Note that for *a* = 1 the PDF *ψ*_*a*_ coincides with the standard normal distribution. To introduce a location and scale parameter, we further define

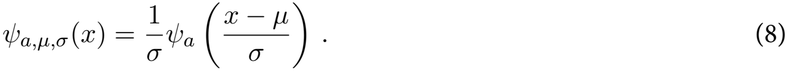

As this distribution is defined in terms of an invertible, differentiable transformation of a Gaussian random variable, it can easily be implemented in frameworks like Pytorch and Pyro.

#### Putting together the mixture model

In the following, the symbol ℙ is used both for probabilities as densities. With the above definitions, we are now positioned to define the mixture model for the *i*-th CFSE log-intensity *x*_*i*_. If we condition on cell *i* having division number *d*_*i*_, The log CFSE intensity has a Normal distribution

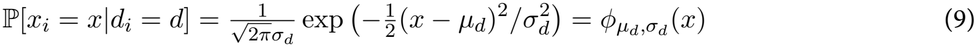

Here *µ*_*d*_ and *σ*_*d*_ were defined above, and depend a number of parameters: the mean and standard deviation of the undivided peak (*m*_0_ and *s*_0_), the spacing between peaks (*h*), diffusion due to unequal division (*w*), and the mean and standard deviation of the auto-fluorescence (*k* and *t*).

Next, let *p*_*d*_ *∈* [0, 1] denote the *a priori* probability of division number *d*, and let *p* denote the simplex (*p*_0_, …, *p*_*K*_), i.e. *p*_0_ + *· · ·* + *p*_*K*_ = 1, then we have

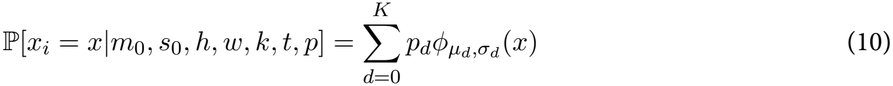

The integer *K* represents the maximum number of divisions allowed in the model.

#### Unstained and unactivated control samples

Our CFSE dataset contains two control samples: cells that were CSFE strained but not activated (hereafter the “unactivated” control), and a population of cells that were not CFSE stained (hereafter the “no CFSE” control). These cell populations can be used to anchor the position of both the undivided peak and the background distribution. Let 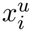 and 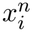 denote the log CFSE intensity of an unactivated and an unstained cell, respectively, then we have

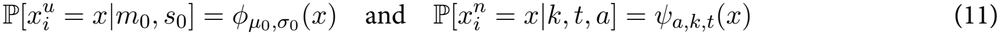

where *ψ* is defined in Eqn 8.

### Accounting for inter-individual variability with hierarchical variational inference

Often one has to combine data from many experiments to study a particular process, where the primary quantities of interest are the fractions of cells in each division class. From this distribution, one can obtain summary statistics such as the mean and standard deviation of the number of cell divisions. However, as each dataset can have slightly different experimental conditions (e.g. flow cytometer calibration, and the specific scientist carrying out the experiments) also nuisance parameters, such as the location of the undivided and background peak, the standard deviation of each division class and background fluorescence, and the spacing between peaks could vary between experiments.

Also the number of sampled cells can vary, making it more difficult to unambiguously identify division peaks in some experiments than in others. However, if between-experiment differences are small, information about nuisance parameters can be shared between experiments in a hierarchical modelling framework. To demonstrate this, we analysed CFSE data from a T-cell activation experiment coming from three different experimental batches, with 6 – 8 individuals per batch. T cells in each dataset were also gated into CD4 and CD8 T cells, adding another hierarchical layer: division number distributions may differ between T cell lineages, while nuisance parameters can be shared between them.

#### Inference framework and observation model

We used the stochastic variational inference method implemented in the python package Pyro (Bingham *et al*., 2018) for parameter estimation. In variational inference, one has to specify a prior distribution *π*, the distribution of the observed data, and a variational distribution *υ*. The distribution of the observed data has been specified in the previous section (Eqn 10 and Eqn 11). However, to make the observation model more robust to outliers in the CFSE fluorescence intensities, we replaced the Gaussian densities *ϕ*_*µ,σ*_ with Student-t densities defined by

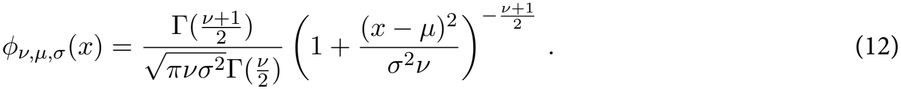

#### Prior distributions and hierarchy

The shape parameter *ν* is shared by all cell types and individuals and was given an improper uniform prior. The primary estimand *p* is given a Dirichlet prior with intensity parameters equal to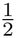, i.e.

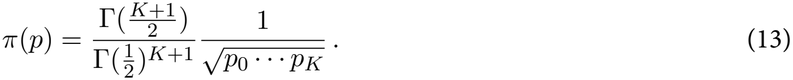

The simplices *p* were both individual and cell-type specific.

The location, scale and skewness parameters (*k, t, a*) for the background distribution, as well as the locations of the undivided cell populations (*m*_0_) were defined on an individual level, and shared between cell types. The scale parameter *s*_0_ was shared between all individuals and cell types. The parameters *k, t, a, m*_0_ and *s*_0_ were given improper uniform priors and were only informed by the data.

To allow for small deviations from one log_2_ step between division number peaks, we equipped the parameter *h* with a shifted log-normal prior

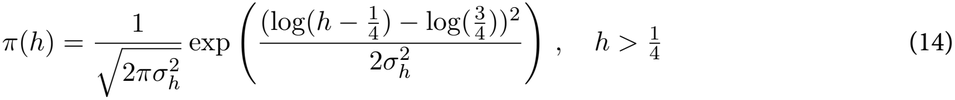

where we chose *σ*_*h*_ = 0.01 to keep *h* close to 1. The spacing parameter was shared between all individuals and cell types.

Similarly, the diffusion parameter *w* used to model the effects of unequal cell division was shared by all individuals and cell types, and was equipped with an exponential prior

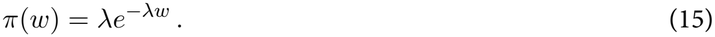

To discourage very large diffusion rates, we chose *λ* = 100.

#### Variational distribution and optimization

Pyro parametrizes simplex-valued random variables with a stick-breaking transform. To construct the simplex 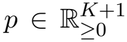, a unconstrained vector *ξ ∈* R^*K*^ is used that is transformed to *p* in two steps. First map the elements of *ξ* to the unit interval with a sigmoid transform: let *ζ*_*d*_ = (1 + exp(− *ξ*_*d*_))^*−*1^ ∈ (0, 1) for *d* = 0, *…, K* − 1, and define *ζ*_*K*_ = 1. Next, the elements of the simplex *p* are defined as

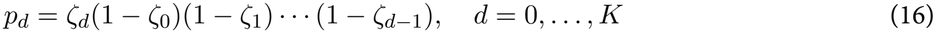

The sum *p*_0_ + … + *p*_*K*_ then forms a telescoping sum that equals 1, showing that *p* indeed is a simplex. We used Pyro’s multivariate normal “autoguide” to define a variational distribution for *p* and the random parameters *h* and *w*, which imposes a multivariate normal distribution on the unconstrained vector 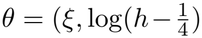, log(*w*)) given by

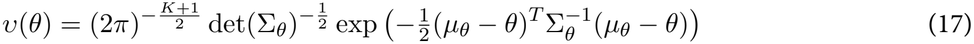

where *µ*_*θ*_ and Σ_*θ*_ are variational parameters that were to be estimated. The remaining nuisance parameters were given Dirac-delta variational distributions. The variational and nuisance parameters were then optimized such that the Kullback Leibler (KL) divergence between the posterior and variational distribution *υ* was minimized. The KL divergence was approximated by sampling from the variational distribution, and parameters were optimized using stochastic gradient descent. Our dataset consisted of 5.3 × 10^5^ cells and we used mini-batches of size 10^4^. The model converged within 100 epochs, using the Adam optimizer with a learning rate of 0.001. The model was fit on an NVIDIA GeForce GTX 1080 Ti GPU, which took below 10 minutes.

### Calibration of division counter mouse models

Let *q* denote the probability that upon division, a cell expresses YFP. When *q* is small, the fraction of cells with division number *n* is approximately *qn*. Each cell in the sample has both a YFP and a CTV fluorescence value, and YFP can be unambiguously dichotomized. For this purpose we fit a mixture model jointly to both YFP status and CTV value. One feature of this approach is a refinement of dealing with ambiguity in assignment of cells to peaks; YFP+ cells should have a higher a priori likelihood of having the higher of the plausible division numbers. Accounting for this will improve our assignment of cells to peaks over methods that are independent of YFP status, such as manual gating or the mixture model methods described above.

Let *x*_*i*_ denote the log_2_ CTV intensity of cell *i* and let *y*_*i*_ ∈ {0, 1} denote the YFP expression status. We have to derive the joint probability distribution of (*x*_*i*_, *y*_*i*_). Denote by *d*_*i*_ ∈ {0, 1, …, *K*} the (unobserved) division number of cell *i*. Conditional on *d*_*i*_ = *d*, the observations *x*_*i*_ and *y*_*i*_ are independent, and we have

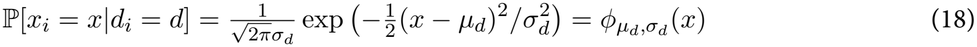

and

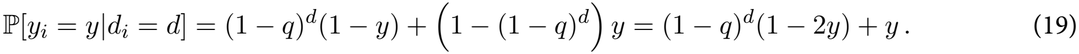

The a priori probability of division number *d*_*i*_ is given by P[*d*_*i*_ = *d*] = *p*_*d*_, where *p*_0_ + … + *p*_*K*_ = 1, and therefore the unconditional probability distribution of (*x*_*i*_, *y*_*i*_) can be written as

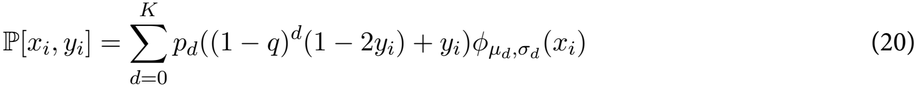

#### Posterior predictive checks

To generate posterior predictive checks for our division number mixture models, we followed the following procedure. First, each cell was probabilistically assigned to a division number class based on the CTV and the YFP expression. YFP is used in this calculation, as YFP positive cells are more likely to have undergone divisions. For a cell with CTV expression *x* and YFP value *y*, the posterior probability of belonging to division class *d* can be derived with Bayes rule:

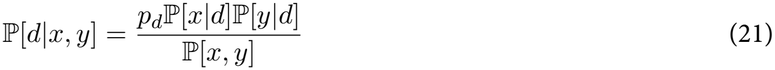

were *P*[*x*|*d*] and *P*[*y*|*d*] are given by Eqn 18 and Eqn 19 and P[*x, y*] by Eqn 20. The probability *p*_*d*_ is the fraction of cells in division class *d*.

Probabilistic assignment was done for each cell CTV *x* and YFP *y*, by sampling *d* from the categorical distribution with probability mass function *d* ⟼ *P*[*d* | *x, y*]. Next, we grouped cells by sampled division class, and calculated the fraction of YFP+ cells in each class. By repeating this procedure 1000 times, we were able to compute quantiles for the YFP positive fraction in each division class, thereby taking uncertainty in division number assignment into account. Each time we sampled a new set of division classes for each of the cells, we also sampled other model parameters from the posterior, thereby also propagating uncertainty in the parameter estimates.

One caveat of this method is that the red dots presented in Fig 4B and 5 are not purely data; they are partially generated by the fitted model. This subtlety for posterior predictive checking is a typical feature of more complex mixture models (van Dorp *et al*., 2025).

#### Post-hoc estimation of the YFP uptake probability

Suppose we are given for each division class *d* the total number of cells *n*_*d*_ and the number of YFP positive cells *k*_*d*_. The expected fraction of YFP positive cells in division class *d* is equal to *Q*_*d*_ = 1− (1 − *q*)^*d*^, resulting in a binomial distribution of *k*_*d*_ with success probability *Q*_*d*_ and population size *n*_*d*_. The observed data *k*_0_, …, *k*_*K*_ therefore has probability mass function

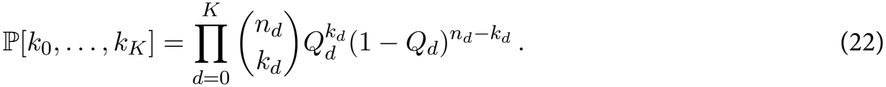

As before, we equip *q* with a Beta 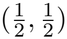 prior and fit the model with SVI. Note that this model can also easily be fit with MCMC, but we choose SVI to be consistent with our other methods.

#### Bi-variate mixture models of CTV and YFP data

Instead of dichotomizing the YFP expression data, for this analysis we used arcsinh-transformed fluorescence values *y*_*i*_. We used a two-component GMM, together with a normalizing flow transform for the distribution of *y*_*i*_. The mixture component weights were derived using the division number *d*.

For the normalizing flow transform we made use of a rational monotonic spline of linear order (Fuhr and Kallay, 1992, Dolatabadi *et al*., 2020). Such a spline *s* is defined by specifying an increasing sequence of *n*+1 knots, as well as function values and slopes at these knots. By default, the spline *s* can be used to model a very wide variety of distributions. In our case, we wanted to preserve the bi-modality of the YFP distribution as much as possible. Therefore, we added a penalty term to our (log) posterior distribution, so that *s* was kept close to the identify function. Details of the parameterization of *s* and how penalization is implemented are given in Supplemental Information.

Next, we formulated a bivariate Gaussian mixture model for the log_2_-transformed CTV values *x*, and the spline-transformed YFP values *z* = *s*^*−*1^(*y*). We again assumed that conditional on the division number, the CTV and YFP values were independent, and used Eqn 18 to model *x*_*i*_|*d*_*i*_ as before. The conditional GMM for *z*_*i*_ was defined as

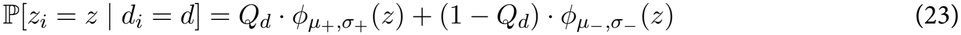

where *µ*_*±*_ and *σ*_*±*_ were the means and standard deviations of the spline-transformed YFP expression for a YFP positive and negative cell, respectively, and as before, *Q*_*d*_ = 1 − (1 − *q*)^*d*^. The unconditional, joint density of (*x*_*i*_, *y*_*i*_) was therefore given by

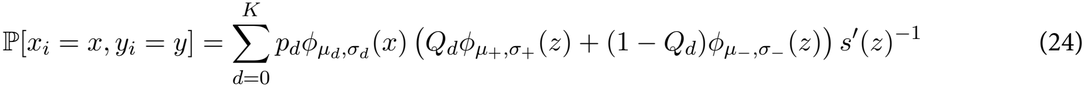

where *z* = *s*^*−*1^(*y*). We chose a spline with *n −* 1 = 7 internal knots on the interval [*−*6, 6].

#### Post-hoc determination of optimal YFP threshold

Using the joint GMM for YFP and CTV, we were able to determine a binary threshold for YFP classification, and assess if our original expert-chosen threshold was any good. For a two-component GMM with weights *w*_*±*_, means *µ*_*±*_, and standard deviations *σ*_*±*_, a decision boundary that minimizes the probability of misclassification can be found by solving the following equation for *z*:

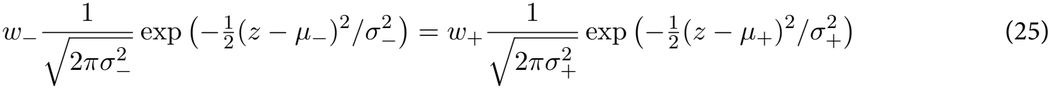

which yields the (spline transformed) YFP intensity *z* at which the weighted component probability densities coincide. After taking the logarithm and rearranging terms, we arrive at the quadratic equation

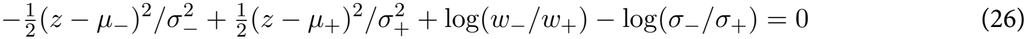

In general this equation has two real solutions; the solution that lies between *µ*_*−*_ and *µ*_+_ gives the optimal decision boundary. In our case *w*_*−*_ and *w*_+_ are given by 1 *− Q*_*d*_ and *Q*_*d*_, respectively, and hence the term log(*w*_*−*_*/w*_+_) = *−* log(*Q*_*d*_*/*(1 *− Q*_*d*_)) and consequently the optimal decision boundary *z* depends on the division number *d*.

### Code availability

Code for fitting the models is available on GitHub: https://github.com/chvandorp/fddpam.git

## Results

### Batch-fitting of CFSE data

First, we used our framework to infer division number distributions for human T cells that were CFSE stained and *in vitro* stimulated with monoclonal antibodies anti-CD3 and anti-CD28. We jointly fit our model to samples from 21 patients, divided into 3 experimental batches. For each sample, cells were gated into CD4 and CD8 T cells. In addition, our analysis included unstained cells, and stained but unstimulated cells. These populations informed the distributions of background fluorescence and the fluorescence of undivided cells, respectively. These anchors helped us to resolve generation numbers in cases where peak occupancies were very low (refer to SI Figures 2,3,4). Representative model fits from each of the 3 batches are shown in Fig 2A, and fits for all individuals are shown in Figs S3, S4, and S5.

**Figure 2:**
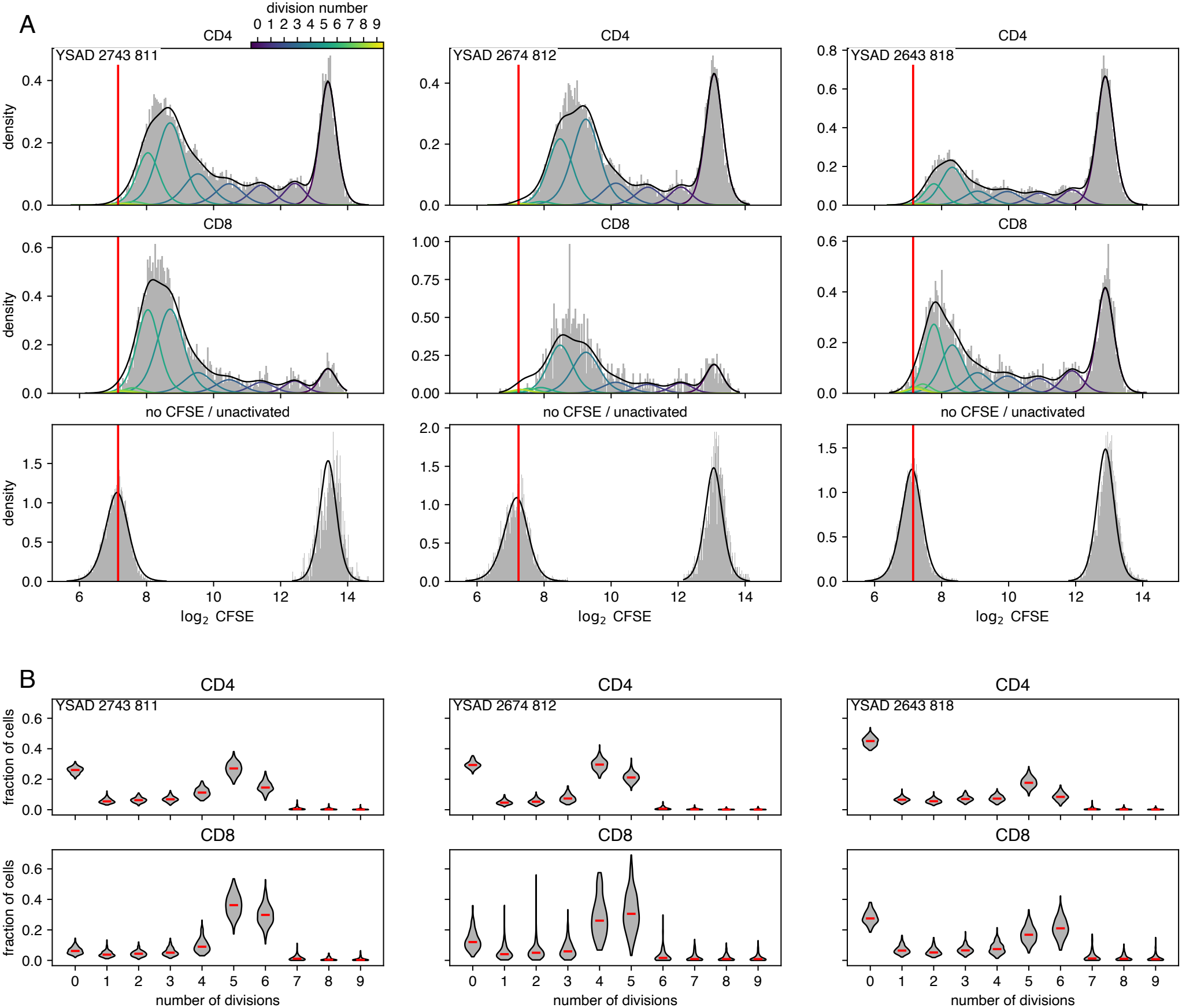
Example fits of mixture model to CFSE data from multiple participants and cohorts. All fits are shown in Figs S3, S4, and S5. **A**. Fits for the mixture model to CD4, CD8 and unstimulated and background CFSE fluorescence data. **B**. Estimates of cell fractions (*p*) in each of the division classes. Red markers show the posterior medians, violin plots show the posterior marginal distributions.

The Gaussian mixture model fit the data remarkably well (by visual inspection), capturing both CFSE peaks for low division numbers, as the less distinguishable distribution of highly-divided cells. Our statistical model for describing the skewed background distribution fit the unstained cells well, yielding moderate skewness parameters (*a* = 0.7 ± 0.1, cf. Fig S2). The locations of mixture components for high division numbers clearly showed “crowding” near the background distribution (locations indicated by the red vertical lines). However, the height of these peaks was generally very small, showing that few cells had divided more than six times.

The primary estimand—the division number distribution *p*—showed a common patten across most individuals and lineages of a high fraction of undivided cells (*p*_0_), lower fractions of cells with 1 – 3 divisions, followed by larger fractions for 4 – 6 divisions and again lower to vanishingly small fractions in the 7 – 9 division classes (Fig. 2B and Fig S6). This also showed that choosing *K* = 9 as the maximum number of divisions was a fair choice. Uncertainty in CD8 T cell division number distributions was larger due to the smaller amount on cells in this T cell populations. Taking this uncertainty in estimates into account is important for downstream statistical analyses (see below). The benefit of fitting the model jointly to this dataset became evident after inspecting a number of examples. Fitting a mixture model to single datasets would have been difficult for CD8 T cells from subject YSAD 2677 (batch 812, Fig S4) due to the small number of CD8 T cells. Also when many cells were sampled, a very small fraction of cells that end up dividing challenges fitting mixture models in isolation (YSAD 2558, batch 811; Fig S3). In this case having data from other individuals in the batch to inform spacing between, and width of peaks may be essential.

#### Division statistics are markedly different between CD4 and CD8 T cells

The two main T-cell lineages, the CD4 and CD8 T cells have very different functions during an immune response, and although both populations expand upon stimulation, the rate of expansion is known to be different between these lineages. Our experimental data and inference method allowed us to quantify lineage-specific expansion rates, taking proper care of uncertainty quantification.

We first calculated the mean number of divisions for each individual and lineage using the equation 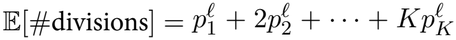. where *ℓ ∈ {*CD4, CD8*}* denotes the T-cell lineage. This showed that the mean number of divisions between between the lineages is strongly correlated across individuals (Fig 3A). At the same time, a CD8 T cell is expected to have divided approximately 1 – 2 times more than a CD4 T cell from the same individual, consistent with higher expansion rates of CD8 T cells compared to CD4 T cells in many experimental settings (De Boer *et al*., 2003, Seder and Ahmed, 2003).

**Figure 3:**
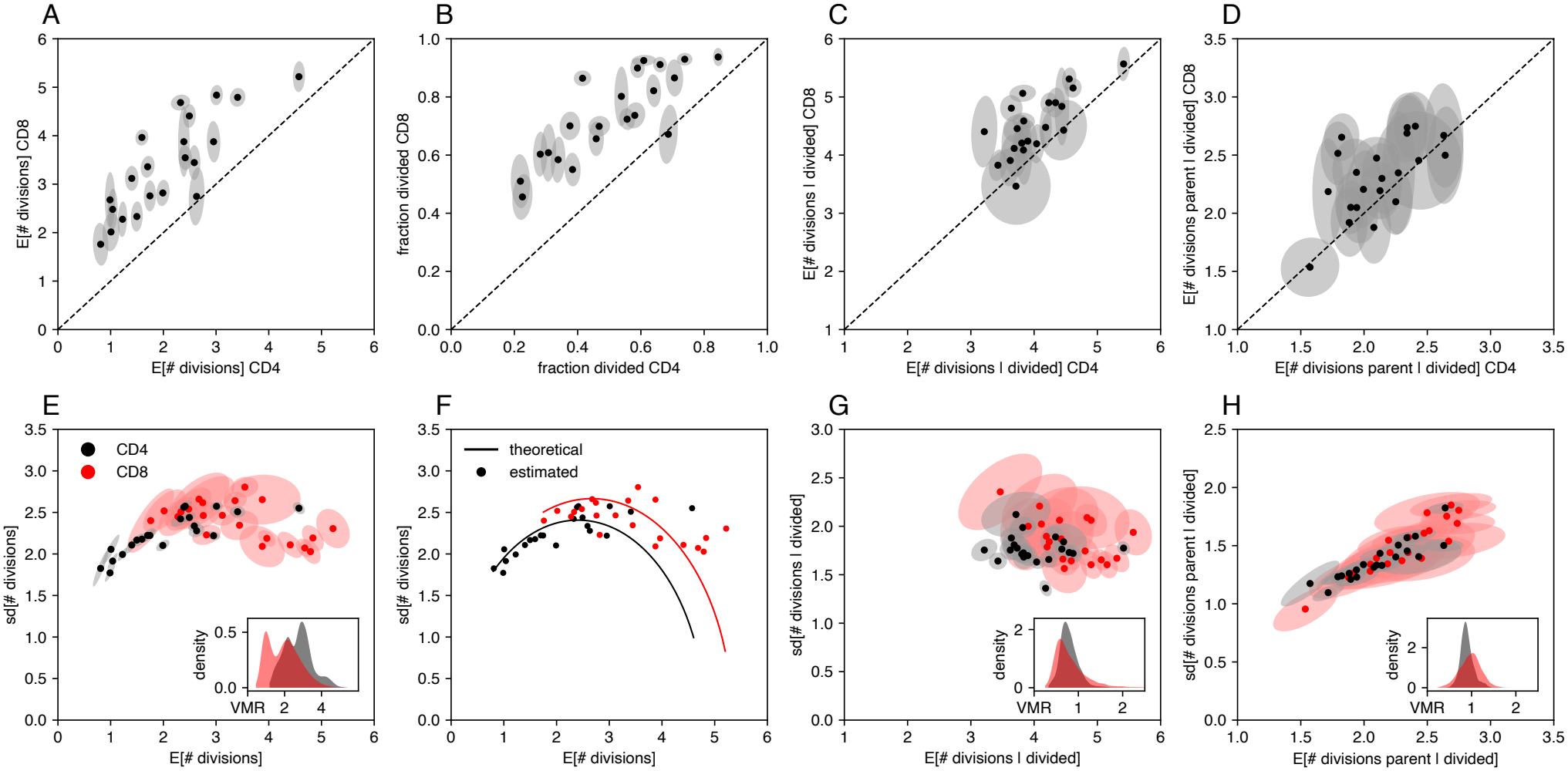
Summary statistics for CD4 and CD8 T cell division numbers. **A.** The average number of divisions. Dots indicate the posterior mean, ellipses the posterior 95% credible region (normal approximation). The x and y-axis show CD4 and CD8 T cell statistics, respectively. **B**. The fraction of cells that divided at least once. **C**. The average number of divisions of cells that divided at least once. **D**. The average number of division of cells that divided at least once, discounted for exponential growth. **E**. The standard deviation (sd) of the number of divisions, plotted as a function of the mean number of divisions. CD4 T cell statistics in black, CD8 in red. The inset shows the variance-to-mean ratio (VMR; Gaussian kernel density estimate of pooled posterior samples). **F**. Theoretical predictions of relation between the standard deviation and mean number of divisions. Dots show the estimates (posterior mean) of the mean and standard deviations of the number of divisions (cf. panel E) The curves show the predicted relationship between the mean and standard deviation assuming a Bernoulli mixture model for the realized number of divisions. **G**. Standard deviations and means of cells that divided at least once. **H**. Standard deviations and means of cells that divided at least once, discounted for exponential growth.

In all our samples, the peak corresponding to undivided cells (*d* = 0) was larger than one would expect by extrapolating back from the peaks at *d* = 1, 2, … divisions (Fig 2A), and this was most notable for the CD4 T cell lineage. We therefore wondered if the consistently higher division number of CD8 T cells was driven by either a higher propensity for activation upon stimulation, or by a bias for more rounds of division once a cell was activated. The fraction of cells that had divided at least once 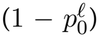 was again strongly correlated between the lineages (Fig 3B) with CD4 T cells around 20 percentage points below CD8 T cells from the same individual. To quantify the mean number of divisions of the cells that had divided, we used the conditional mean defined by 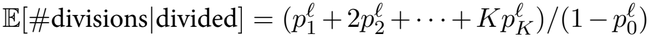. These conditional means were still correlated between the CD4 and CD8 lineages, and CD8 T cells had divided more on average than their CD4 counterparts, albeit less substantially than in the unconditioned case (Fig 3C). This analysis showed that both the differential fraction of cells that are activated and start dividing, as well as the number of divisions of activated cells are responsible for the higher expansion rate in CD8 versus CD4 T cells.

Up to this point, we had looked at the observed number of divisions of the cells in the sample. A possibly more biologically relevant quantity is number of times an activated cell *will divide*, which is not directly observed. We could estimate this quantity by exponentially discounting the division number distribution. We defined 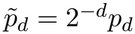 *c*, where *c* is chosen such that 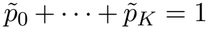. The average number of times that an activated parent cell divides was then given by 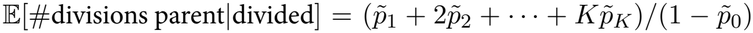. These conditional parent division numbers were still correlated between the CD4 and CD8 lineages (Fig. 3D), but CD8 T cells only showed a slight bias towards more division compared to CD4 T cells, often with credible regions crossing the identity diagonal. This suggested that the observed difference between the number of CD4 and CD8 T cell divisions (Fig 3C) could be the result of only a very small bias of the CD8 parent population, which was then exacerbated by exponential growth.

In addition to the mean number of divisions, we also aimed to characterize the standard deviation and dispersion of the division number. Taking the observed number of divisions (not conditioning on activation and not discounting exponential growth), we found a striking relation between the mean and standard deviation of the division number (Fig 3E). We found that this pattern could be explained mathematically by the fact that the observed number of divisions are strongly influenced by the fraction of cells that were (not) activated upon stimulation. The concave relationship therefore followed from the relation between mean and variance of a Bernoulli random variable, as is explained in Supplemental Information and showed in Fig 3F.

When we removed the effect of the faction of undivided cells, the concave relation between mean and standard deviation disappeared (Fig 3G) and when we discounted for exponential growth, we found a remarkably constraint and approximately linear relation between the mean number divisions of activated target cells and corresponding standard deviation. Looking further at the variance-to-mean ratio (VMR), we found that the number of divisions of activated parent cells had an approximately equidispersed distribution (VMR ≈1, Fig 3H inset). This finding could be useful for informing models of T cell expansion dynamics. The distributions of observed division numbers were either highly overdispersed (non-conditional, Fig 3E inset) and underdispersed (conditioned on *d >* 0, Fig 3G inset).

### Jointly fitting cell-division mixture models and division counter data

In the analyses above we fitted mixture models to CFSE data with the sole purpose of estimating the fraction of cells in each division class. These fractions, and statistics derived from them, can be used in downstream analyses as we have shown here and previously (Roostaei *et al*., 2026). However, division mixture models can also be used integrated into other statistical models. To demonstrate this, we made use of data from a mouse model in which division of cell in the presence of tamoxifen induces permanent expression of yellow fluorescent protein (YFP) that is inherited by its descendents and is detectable by flow cytometry (Lukas *et al*., 2023). In this construct, induction of YFP occurs with a fixed and small probability *q* per division. This low efficiency has the advantage of allowing one to estimate the mean number of divisions that a population underwent during the tamoxifen treatment window. If *ρ* is the division rate, such that within a sufficiently small interval *δt, ρδt* is the probability that any given cell divides and Δ*T* is the duration of tamoxifen administration, then under reasonable assumptions (see Supplemental Information) the mean number of divisions of the population during the treatment window is equal to 2*ρ*Δ*T*. Furthermore, if *F* is the fraction of cells expressing YFP at the end of treatment window, then the mean number of divisions relates to *F* and *q* as

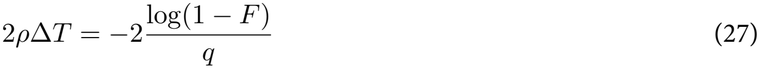

which is approximately 2*F/q* when *F* is small (see Supplemental Information). Note that in order to get a precise estimate of 2*ρ*Δ*T*, one requires a tight estimate of 1*/q*. Simply taking the reciprocal of the estimate 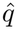of *q* may lead to bias and large uncertainty. For example, the delta method (van der Vaart, 1998) dictates that the variance of 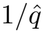 is approximately 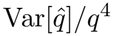. When *q* is small, the factor 1*/q*^4^ may therefore inflate the uncertainty in the estimate of 2*ρ*Δ*t*. Having tight estimates of *q* is therefore highly desirable.

Our objective was to use our GMM method to calibrate this system and estimate *q*. We used data from an experiment in which mouse first received cells from a division-reporter donor mouse that were stained with CTV. This allowed us to both track YFP uptake, and how this changed per CTV-defined division class. Based on the fact that the expected fraction of YFP^+^ cells among cells that that divided *d* times was 1− (1− *q*)^*d*^, we derived a statistical model that jointly identifies division classes using our GMM method, and can be used to simultaneously estimate *q* (see Methods). This model fitted the data exceedingly well (by visual inspection; see Fig 4), and yielded a YFP uptake probability estimate of *q* = 0.014 ± 0.0004 per division. For this analysis we did not include unstained cells and unstimulated cells to inform the background and undivided peak distributions, as the background distribution was very wide and skewed. Instead we imposed moderately informative priors for the background parameters *k* and *t*. This showed that even when control samples are not available, the method is still applicable.

**Figure 4:**
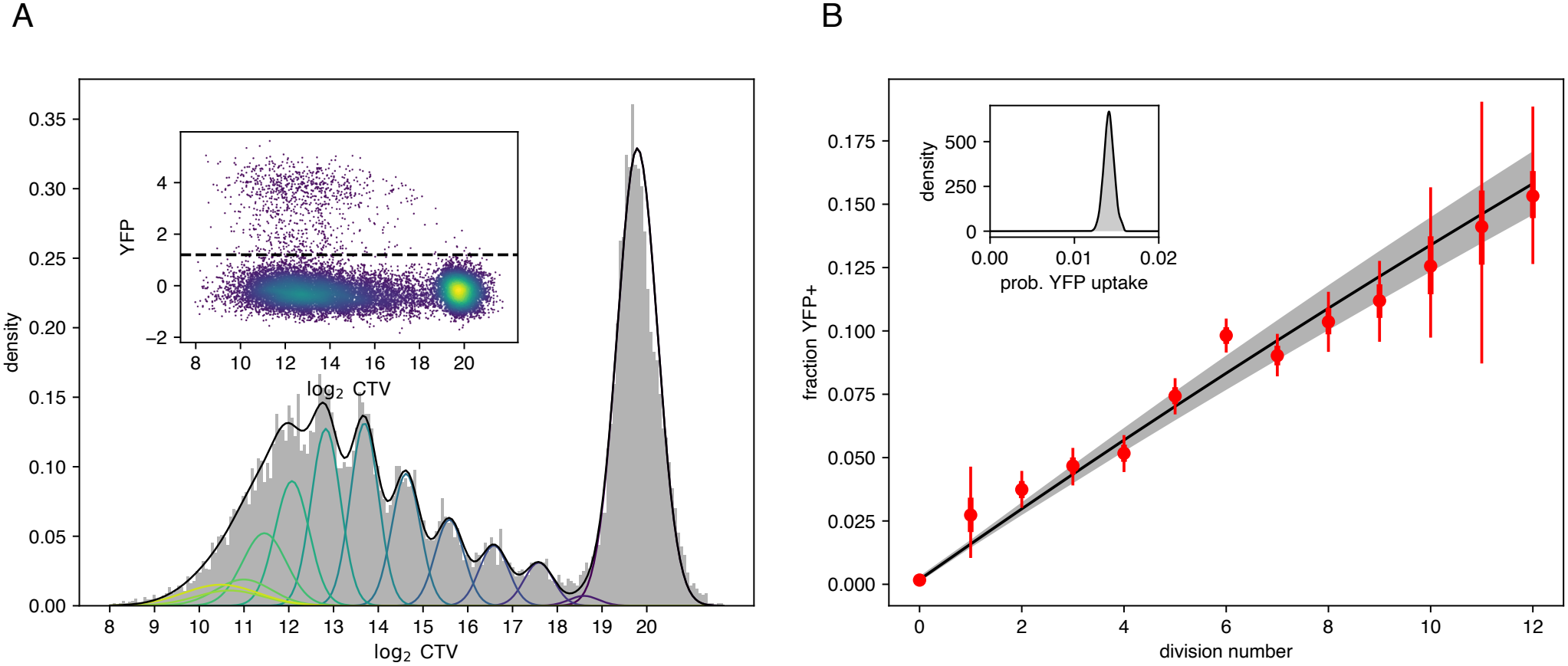
Joint fit of YFP division counter model. **A.** Data and mixture model fit to CTV fluorescence intensity. **B**. Inferred YFP uptake probability as function on the number of divisions. The curve shows 1− (1− *q*)^*d*^ for division number *d*, with 95% CrI indicated as a gray envelope. The red dots and bars show the posterior medians, IQR and 2.5–97.5 percentiles of the inferred fraction of YFP^+^ cells per division class as explained in Methods.

Previously, we used manual gating to estimate the YFP uptake probability *q*, and we were therefore interested in potential biases that less sophisticated estimation methods introduce. One possible source of bias is that a cell that is YFP^+^ more likely has a higher division number that a YFP^-^ cell with the same CTV intensity. This means that failure to incorporate YFP data in division number classification could lead to an inflated estimate of *q*. To test if this was the case for our data, we used manual gating to perform a non-probabilistic classification of each cells division number (Fig S7A). However, fitting a simple model to gated cell counts (described in detail in Methods) resulted in a highly similar estimate of the YFP uptake probability *q* = 0.015± 0.001 per division, albeit with a two-fold larger uncertainty than with the joint estimation method (Fig S7B). This showed that for this experiment, manual gating was a reliable method for estimating the YFP uptake probability.

#### Accounting for uncertainty in YFP classification

To classify cells as YFP positive or negative, we so far used an expert-chosen threshold of YFP fluorescence intensity. To assess to what extent the estimates of *q* presented in Fig 4B and S7B were dependent on this threshold, we re-fitted the model using a range of different thresholds between the higher density regions YFP expression (range 1 – 3, Fig 4A inset). We found a strong linear dependence of the estimated *q* on the chosen threshold, with estimates ranging from 1.5% for the lowest threshold to 0.9% for the highest threshold (Fig S8). The uncertainty in the estimate was not markedly affected by the choice of threshold.

We therefore wondered if mixture modelling could also be applied to avoid dependence on an expert-chosen cut-off value, thereby reducing operator-induced variability in estimates. An obvious and simple choice would be to use a two-component Gaussian mixture model for the YFP fluorescence intensity, and let the mixture weights be determined by the division number. However, we found that the bimodal YFP distribution was not accurately captured by a mixture of two Gaussians. We therefore additionally made use of a “normalizing flow”—an idea borrowed from deep learning—to transform the data such that it was better captured by a GMM (see Methods).

The bivariate mixture model fitted the data well (Fig 5A), and led to estimates of *q* that were highly consistent with our previous estimates (*q* = 0.016 ±0.0005, Fig 5B), showing the quality of our expert-chosen threshold. As we now had a mixture model calibrated on YFP data, we were able to derive a model-based YFP classification of cells. However, as the mixture weights depended on the division number, the model-based classification boundary also depends on the division number (see Methods). We indicated the optimal, model-derived threshold in Fig 5A (black, dashed curve). The inferred normalizing flow (Fig S9A) was close to the identity map, and posterior predictive checks stratified by division number show that the two-component GMM model fits the spline-transformed data well (Fig S9B).

**Figure 5:**
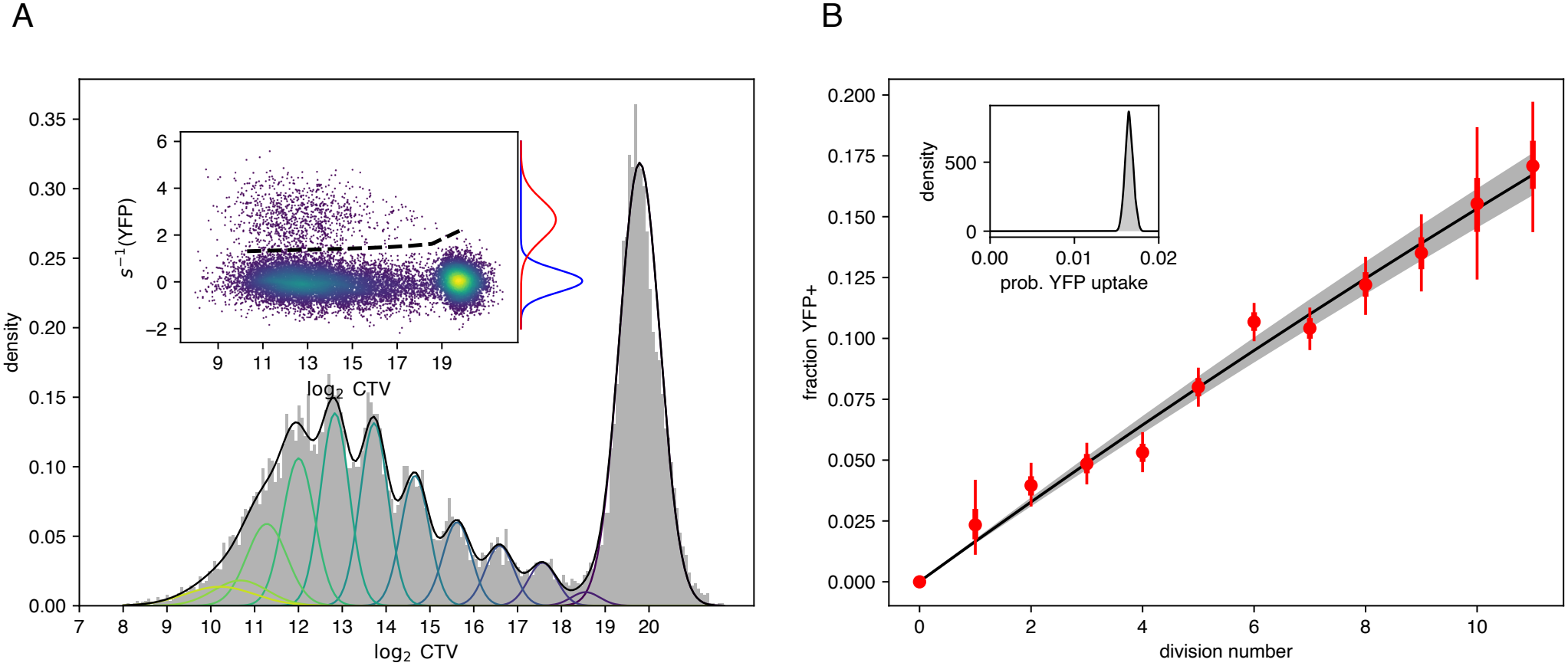
Joint bivariate GMM fit of YFP division counter model. **A.** Data and mixture model fit to CTV fluorescence intensity. The dashed line shows the optimal division number-dependent YFP classification threshold, and the bell curves show the mixture components for YFP^+^ (red) and YFP^-^ (blue) cells. **B**. Inferred YFP uptake probability as function on the number of divisions. The curve shows 1− (1 − *q*)^*d*^ for division number *d*, with 95% CrI indicated as a gray envelope. The red dots and bars show the posterior medians, IQR and 2.5–97.5 percentiles of the inferred fraction of YFP+ cells per division class as explained in Methods.

## Discussion

We developed a method for inferring division number distributions from dye-dilution cell proliferation assays. Our method treats background fluorescence as an integral part of the data-generating process, and allows for joint parameter inference from datasets with multiple batches, samples and cell types. We demonstrated the method with two datasets: One dataset contained samples from multiple human participants and two different cell types. We used this dataset to compute and compare summary statistics for division numbers of CD4 and CD8 T cells while propagating uncertainty quantified by our method. The other dataset contained T cells from a single division-counter mouse experiment. This data allowed us to show how to integrate more complex statistical models with our method and estimate parameters of interest jointly instead of post-hoc.

Using our model, we were able to estimate that only a very small fraction of the initial human T cell population divided more than 6 times, and that this fraction was generally lower for CD4 T cells. Such an inference would have been challenging without mixture modelling, but also without using background data and taking background fluorescence explicitly into account. In addition, we were able to more precisely estimate the probability that division induces heritable yellow-fluorescent protein (YFP) expression in a division counter mouse model. Such estimates might be highly relevant for answering questions about how division is linked to T cell ontology. However, we also showed that estimates based on manual gating were very close to the estimates produced by our method, suggesting that careful manual gating of high quality data likely produces reliable estimates. A future research direction would be to combine data from multiple division counter experiments and quantify the between-animal heterogeneity in YFP uptake probability.

There are many methods available for performing automatic gating of flow cytometry, with varying degrees of supervision. Gaussian mixture models feature commonly in these methods (see, for example, Gett and Hodgkin (2000), Hyrien and Zand (2008), Chan *et al*. (2010), Shokhirev and Hoffmann (2013)). Our method accounts heuristically for asymmetric partitioning of dye between daughter cells with a drift parameter, and how this impacts the identifiability of peaks. Others have modelled this process explicitly (Bocharov *et al*., 2013, Jafarpour, 2026). The degree of asymmetry has been quantified with imaging experiments (Jung *et al*., 2014, Caudo *et al*., 2025), which might be used to inform the prior on the diffusion parameter.

Our method can easily be generalized to encode dynamic processes by specifying complex prior distributions on the division classes (Yates *et al*., 2007, Belluccini *et al*., 2022). Currently the division number probability vector *p* is equipped with a Dirichlet prior, but one can easily make the *p*_*d*_ dependent on a dynamic model that predicts how many cells of generation *d* = 0, 1, … exist at the time of sampling. Such models typically depend on parameters, each with a univariate prior, which together define a multivariate prior distribution for *p*. Further, the number of modelled cell types could be extended or even inferred using a combination of conditional variational autoencoder and mixture models (van Dorp *et al*., 2025). Combining samples from multiple time points post-activation could contribute to detailed quantification of division and differentiation during an immune response.

## Statements and Declarations

### Declarations

All participants provided informed written consent using protocols approved by Columbia University’s institutional ethics review board. Consent to Publish declaration: not applicable.

### Ethics

Ethics declaration: not applicable

### Author Contributions

CHvD performed all computational analyses. HT provided human T cell proliferation data. JC provided mouse data. YS, PLdJ provided funding and technical assistance. BS supervised the mouse data acquisition and performed manual gating analyses. AJY conceptualised the study. CHvD and AJY drafted the manuscript. All authors reviewed the manuscript.

### Data Availability

All data and code are available at https://github.com/chvandorp/fddpam.git

## Supplemental Information

### An approximation of the variance of fluorescence intensity

Here, we will derive Eqn 5 from the main text. Using our second order Taylor approximation

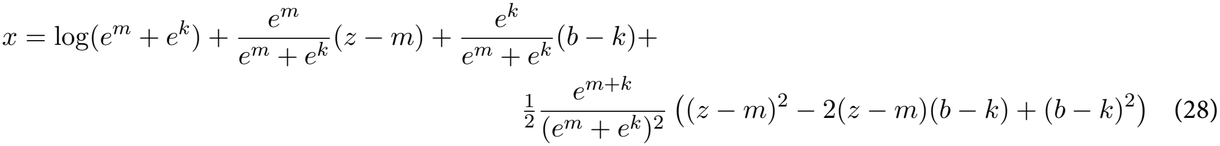

and the resulting expectation of *x*

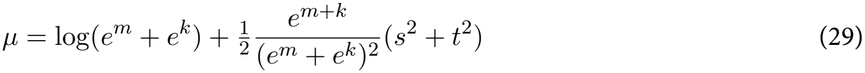

we can compute the variance by taking the expectation of

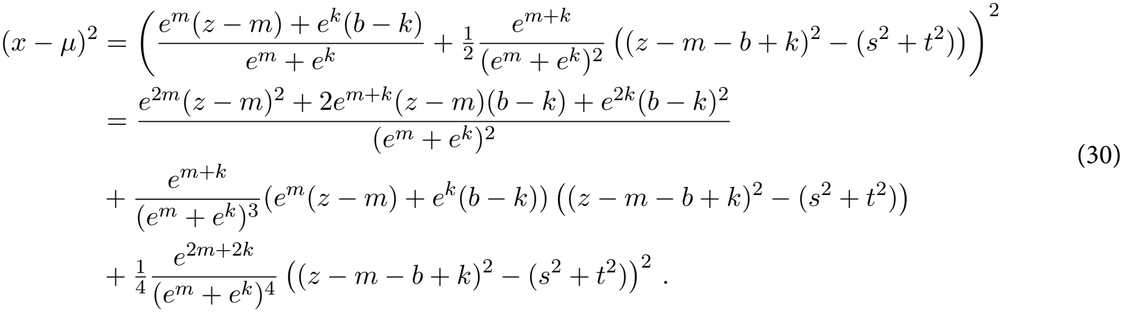

The first term of the right-hand-side (RHS) of Eqn 30 has expectation

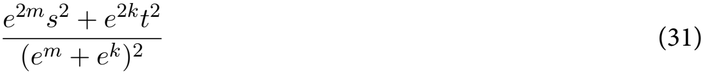

because *z* and *b* are independent. The second term of the RHS of Eqn 30 has zero expectation, because it consists of only odd powers of (*z − m*) and (*b − k*). Finally, for the third term of the RHS of Eqn 30, we expand

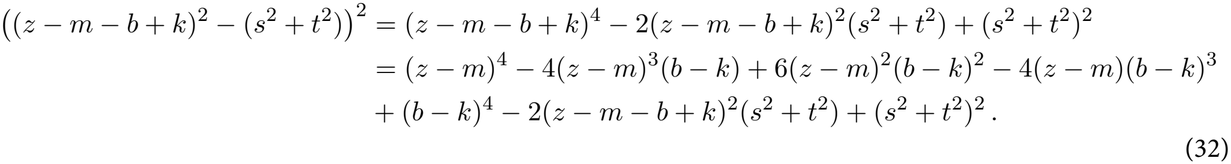

As *E*[(*z − m*)^4^] = 3*s*^4^, and *E*[(*b− k*)^4^] = 3*t*^4^, and expectations of odd powers of (*z− m*) and (*b− k*) vanish, the expectation of Eqn 32 is equal to

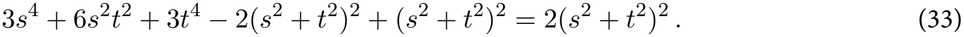

After collecting terms, we therefore find that the variance of *x* is equal to

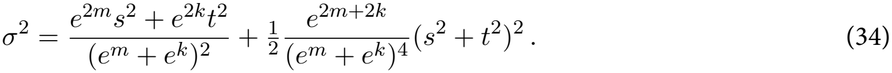

### Estimating the expected number of divisions during the treatment window

There are several ways of deriving / approximating the expected number of divisions within the Tam treatment window. Here we use a system of ODEs to link the number of divisions to the YFP uptake probability and the fraction of YFP positive cells.

Let *x* and *y* denote the number of YFP negative and positive cells, respectively. Upon division, YFP- cells become YFP+ with probability *q*, and YFP+ cell remain YFP+. We therefore get the following system of ODEs:

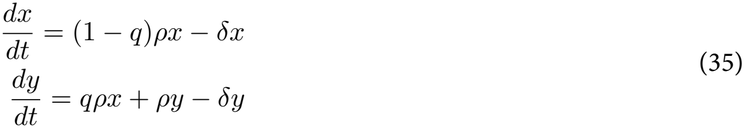

with initial condition *x*(0) = *x*_0_ and *y*(0) = 0. Here *t* = 0 is the time Tam treatment starts. This linear system of ODEs has solution

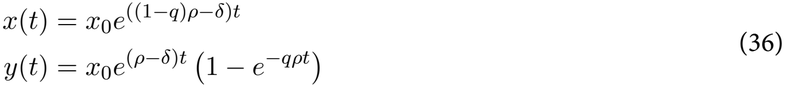

At time *t* during treatment, the fraction of YFP+ cells is therefore

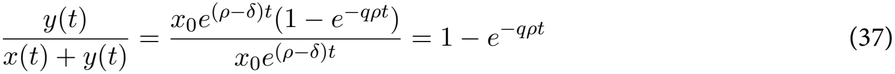

Post Tam treatment, the fraction *F* of YFP+ cells is expected to remain constant. Therefore, if Δ*T* is the length of the treatment window, and drug washout is fast, we get

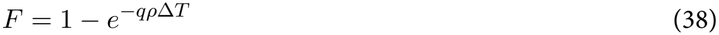

or equivalently, the mean number of divisions during the treatment window is equal to

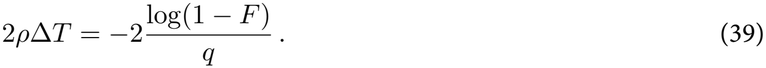

To explain the factor 2, we write *z* = *x* + *y* for the total number of cells, irrespective of YFP status. Then *z*(*t*) = *x*_0_*e*^(*ρ−δ*)*t*^. If we keep track of division number within the treatment window, and let *z*_*n*_(*t*) denote the number of cells that have divided *n* times, then we get an infinite dimensional system of ODEs

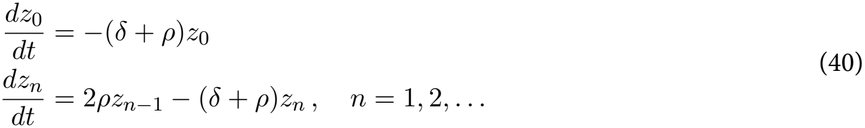

with initial condition *z*_0_(0) = *x*_0_ and *z*_*n*_(0) = 0 for *n >* 0. This system has solution

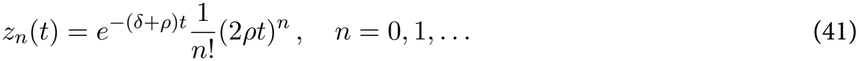

and hence *z*_*n*_(*t*)*/z*(*t*) = *e*^*−*2*ρt*^(2*ρt*)^*n*^*/n*! for *n* = 0, 1, … At time *t*, the distribution of the number of divisions *n* is therefore Poisson with mean 2*ρt*.

### Accounting for the effect of unequal distribution of the dye between daughter cells

Eqn 6 in the main text can be substantiated using a Taylor approximation. Suppose that *U* is a random variable on the unit interval determining the faction of dye inherited by one of the daughter cells of a dividing cell. As the other daughter cell inherits a fraction 1 −*U* of the dye, *U* has a symmetric distribution with mean 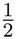, and denote *ω*^2^ = Var[*U*]. Let *Z* denote the log dye concentration of a cell with division number *d*. We assumed that *Z*~ *N* (*m*_*d*_, *s*_*d*_). After the next division, the daughter cell has dye distribution *Z* + log(*U*). We wanted to approximate log(*U*) with a Gaussian and therefore calculate its mean and standard deviation. If we assume that the density *p*_*U*_ (*u*) of *U* is log-concave (i.e. *u* ⟼ log *p*_*U*_ (*u*) is concave), than it can be shown (Kwapień *et al*., 1996) that for any real numbers *n ≥ m >* 0

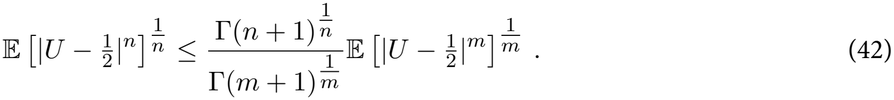

If we choose *n* ∈ *Z*_*≥*2_ even and *m* = 2, we find that the the moments central moments of *U* can be bounded as follows

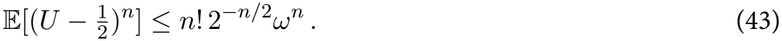

Also note that the odd central moments of *U* all vanish. The requirement that *p*_*U*_ is log-concave accommodates many common distributions, like a (truncated) Gaussian, or the Beta distribution with intensity parameters *>* 1. We then expanded log(*U*) as

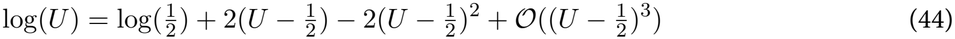

which leads to an expansion of the expectation

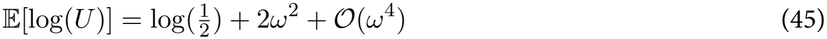

and for the variance, we first compute the square of log(*U*):

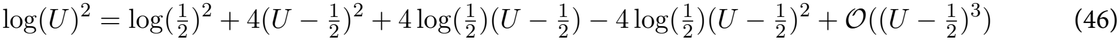

which has expectation

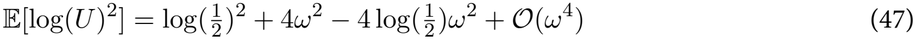

which means that

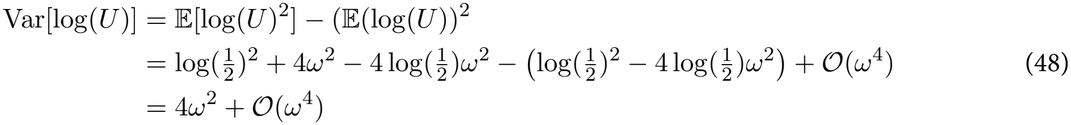

We then ignored terms of order *ω*^2^ and defined *w* = 2*ω*, and found that we could approximate *Z* + log(*U*) with a Gaussian with mean 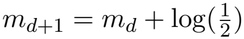 and standard deviation

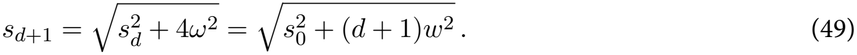

### Parametrization of a penalized rational spline

To fit a two-component mixture model to the YFP data, we used a normalizing flow transform defined by a rational monotonic spline of linear order (Fuhr and Kallay, 1992, Dolatabadi *et al*., 2020). Such a spline *s*(*y*) is defined by specifying an increasing sequence of knots *y*_0_, *y*_1_, …, *y*_*n*_, as well as function values *s*_0_, *s*_1_, …, *s*_*n*_ an positive derivatives *g*_0_, *g*_1_, …, *g*_*n*_ at these knots. The values between two consecutive knots *y*_*k*_ and *y*_*k*+1_ are defined using a piecewise rational function with two parts

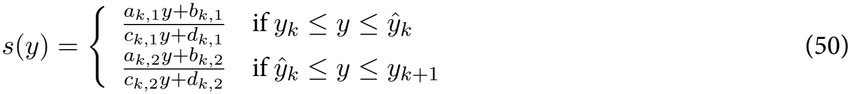

where 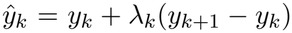= *y*_*k*_ + *λ*_*k*_(*y*_*k*+1_ − *y*_*k*_). The values *λ*_0_, …, *λ*_*n−*1_ are taken in the unit interval so that *y*_*k*_≤ 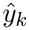 ≤ *y*_*k*+1_, and the coefficients *a*_*k,i*_, *b*_*k,i*_, *c*_*k,i*_, *d*_*k,i*_ can be taken such that *a*_*k,i*_*d*_*k,i*_ − *b*_*k,i*_*c*_*k,i*_ = 1, and can easily be solved from the following equations:

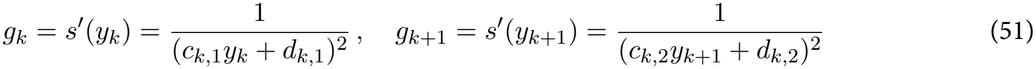

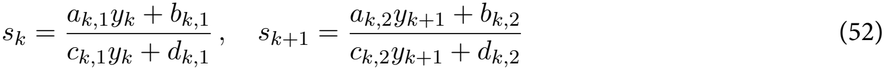

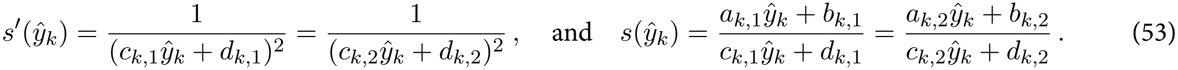

Notice that we have 6 degrees of freedom, and 6 equations to solve. With this choice of coefficients, the spline function *s*(*y*) is *C*^1^ on [*y*_0_, *y*_*n*_] and because for some *k* and *i*, we have *s*^*′*^(*y*) = (*c*_*k,i*_*y* + *d*_*k,i*_)^*−*2^ *>* 0, the spline *s* is a monotonic, increasing function. This ensures that *s* : [*y*_0_, *y*_*n*_] *→* [*s*_0_, *s*_*n*_] is a bijective map. The inverse is easily calculated and is again a rational linear spline, as the inverse of the rational transformation 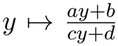 is given by 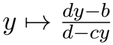.

The spline *s* can be used to model a very wide variety of distributions. For this, one starts with a baseline distribution function *p*_*Z*_(*z*), where *s*(*z*) = *y*. The distribution function *p*_*Y*_ (*y*) then satisfies *p*_*Y*_ (*y*) = *p*_*Z*_(*z*)*s*^*′*^(*z*)^*−*1^. Even if *p*_*Z*_(*z*) is a simple unimodal standard normal PDF, the resulting distribution can (depending on the number of knots) have many modes. In our case, *p*_*Z*_(*z*) is a two component GMM, and we wanted to preserve this bi-modality as much as possible. Therefore, we added a penalty term to our (log) posterior distribution, so that *s* was kept close to the identify function. In Pyro, the rational spline is re-parametrized with unconstrained parameters *w*_*k*_, *h*_*k*_, *v*_*k*_ and *u*_*k*_ ∈ ℝ from which the spline parameters *y*_*k*_, *s*_*k*_, *g*_*k*_ and *λ*_*k*_ are calculated as follows. The knot locations are calculated using a “softmax” transform, a cumulative sum and an affine transformation:

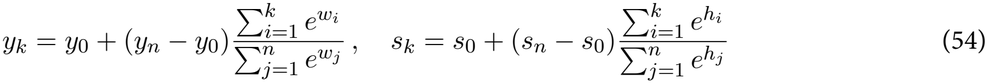

The gradients *g*_*k*_ are calculated from *v*_*k*_ using a “softplus” transform, and to compute *λ*_*k*_ the “expit” of *u*_*k*_ is taken:

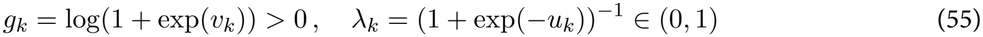

To penalized large deviations from the identity function, the boundary points and gradients were set to (*s*_0_, *s*_*n*_) = (*y*_0_, *y*_*n*_), and (*g*_0_, *g*_*n*_) = (1, 1). We then added the following terms to the log-posterior:

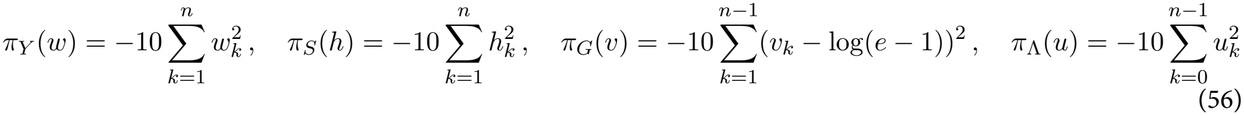

making sure that *w*_*i*_ and *h*_*i*_ are close to zero, and consequently that the *y*_0_, …, *y*_*n*_ and *s*_0_, …, *s*_*n*_ are close to uniformly spaced points on the interval [*y*_0_, *y*_*n*_]. The penalties for *v* and *u* make sure that the gradients *g*_*k*_ are close to 1, and the intermediate points 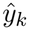 are close to the midpoints 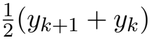.

For out bivariate mixture model, we chose a spline with *n −* 1 = 7 internal knots on the interval [*y*_0_, *y*_*n*_] = [*−*6, 6].

### A Bernoulli mixture model explains the relation between the mean and standard deviation of the number of divisions

In Fig 3E we observed an intriguing relation between the mean and standard deviation of the number of divisions of CD4 and CD8 T cells in the CFSE T cell activation experiment. Here, we show that this can be explained by the fact that only a fraction of stimulated cells gets activated and starts dividing.

Recall that *p*_0_ is the probability that a cell does not divide upon stimulation. Let *B~* Bernoulli(1− *p*_0_) denote the random variable that a cell divides at least once, and let *N >* 0 be the number of divisions of an activated cell.

The number of divisions *d* of a cell is then equal to the product *BN* and we easily calculate

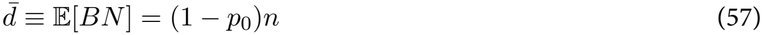

where *n* = *E*[*N*] and

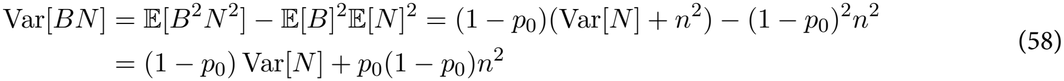

Next, we use the observed dispersion index of the number of divisions of activated cells to approximate Var[*N*] heuristically. Assuming that *v* = Var[*N*]*/E*[*N*] is constant across samples, we can approximate Var[*N*] *≈ vn* and we get by substituting 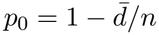 that

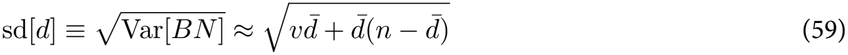

Using CD4 and CD8 lineage-specific estimates of *v* and *n* aggregated over all samples (see Fig 3G), we plotted Eqn 59 together with point estimates of the mean and standard deviations of the division numbers (Fig 3F). This theoretical prediction coincides to a large extent with the observed concave relationship, although the prediction breaks down for large mean division numbers. This is likely due to the fact that we assumed a constant dispersion index across individuals.

**Figure S1:**
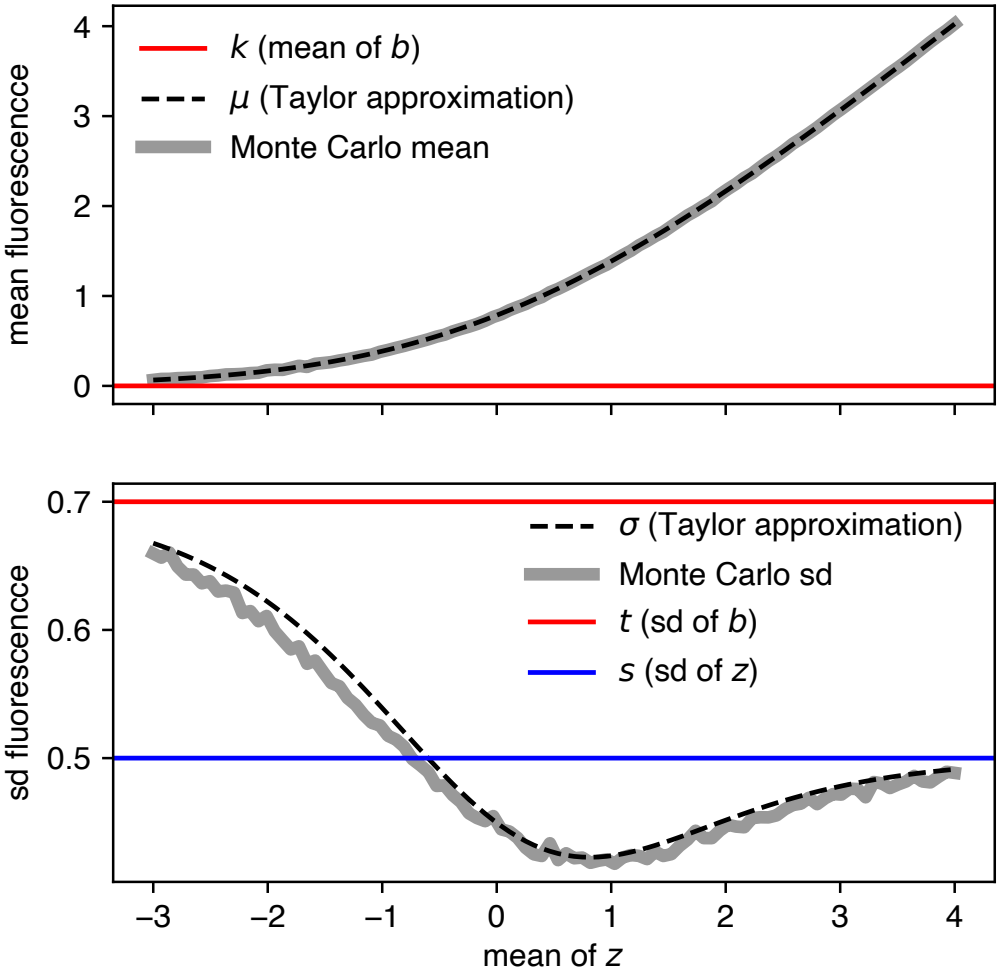
Monte-Carlo validation of Taylor approximations for mean and standard deviation of fluorescence intensity. Comparison of means and standard deviations using the Taylor approximations (Equations 4 and 5), and calculated through Monte Carlo sampling. For Monte Carlo sampling, we sampled two random deviates *z*_*i*_ ~ *N* (*m, s*) and *b*_*i*_ ~ *N* (*k, t*), and calculated 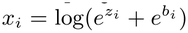. We then took the sample mean and standard deviation (sd) of the *x*_*i*_, based on 10 000 pseudorandom samples. Chosen values were *s* = 0.5, *k* = 0, and *t* = 0.7.

**Figure S2:**
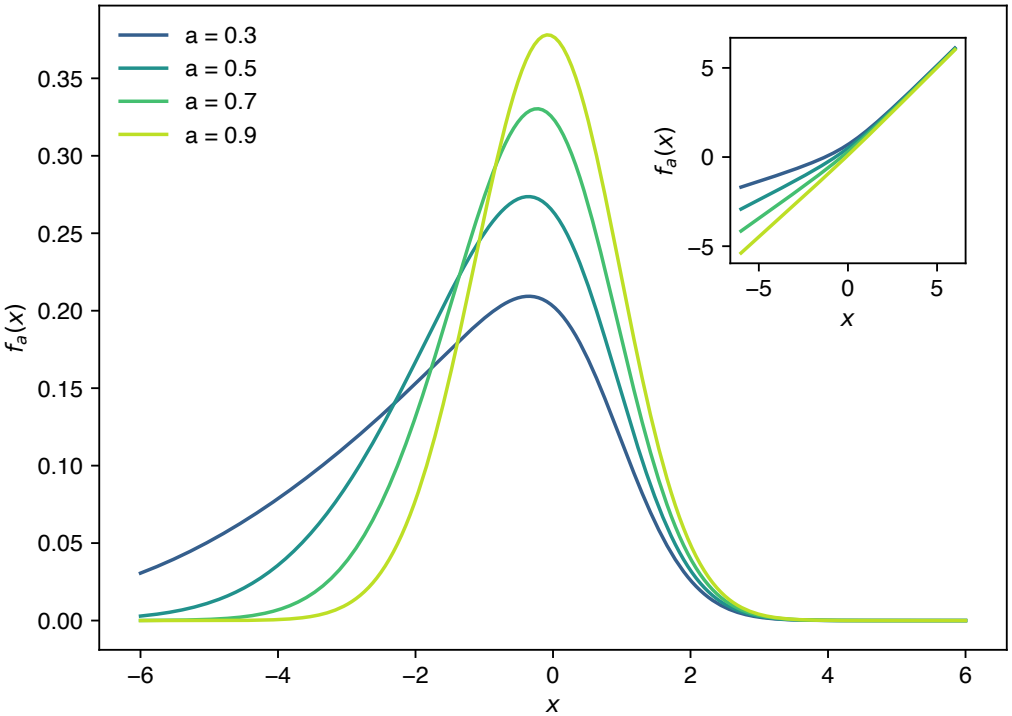
Visualisation of skewed normal distribution. For four different values of *a* the PDF *ψ*_*a*_(*x*) is shown. Inset axes shows the transformation *f*_*a*_(*x*).

**Figure S3:**
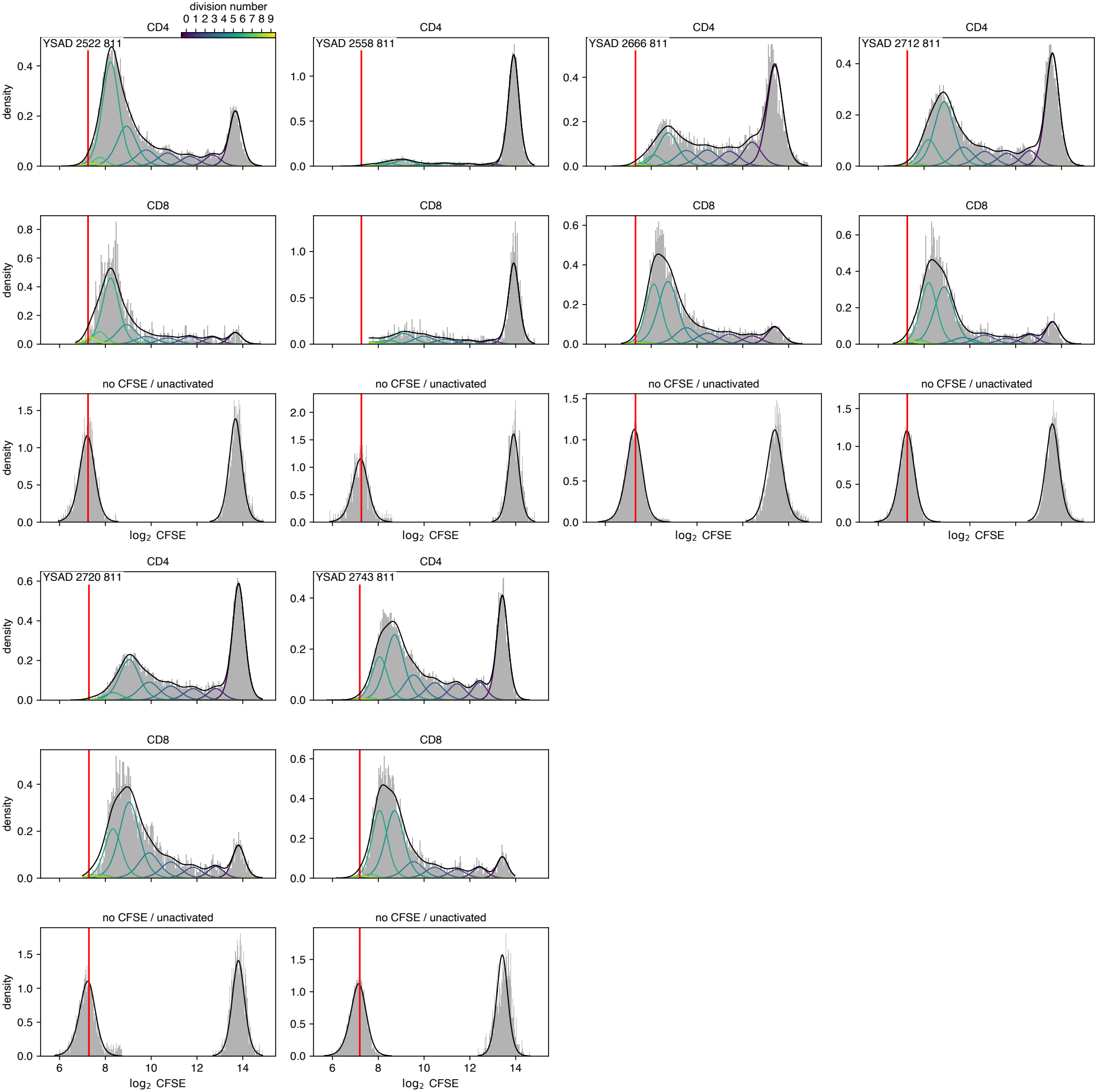
GMM model fits to CFSE panel data. Fits for cohort 811.

**Figure S4:**
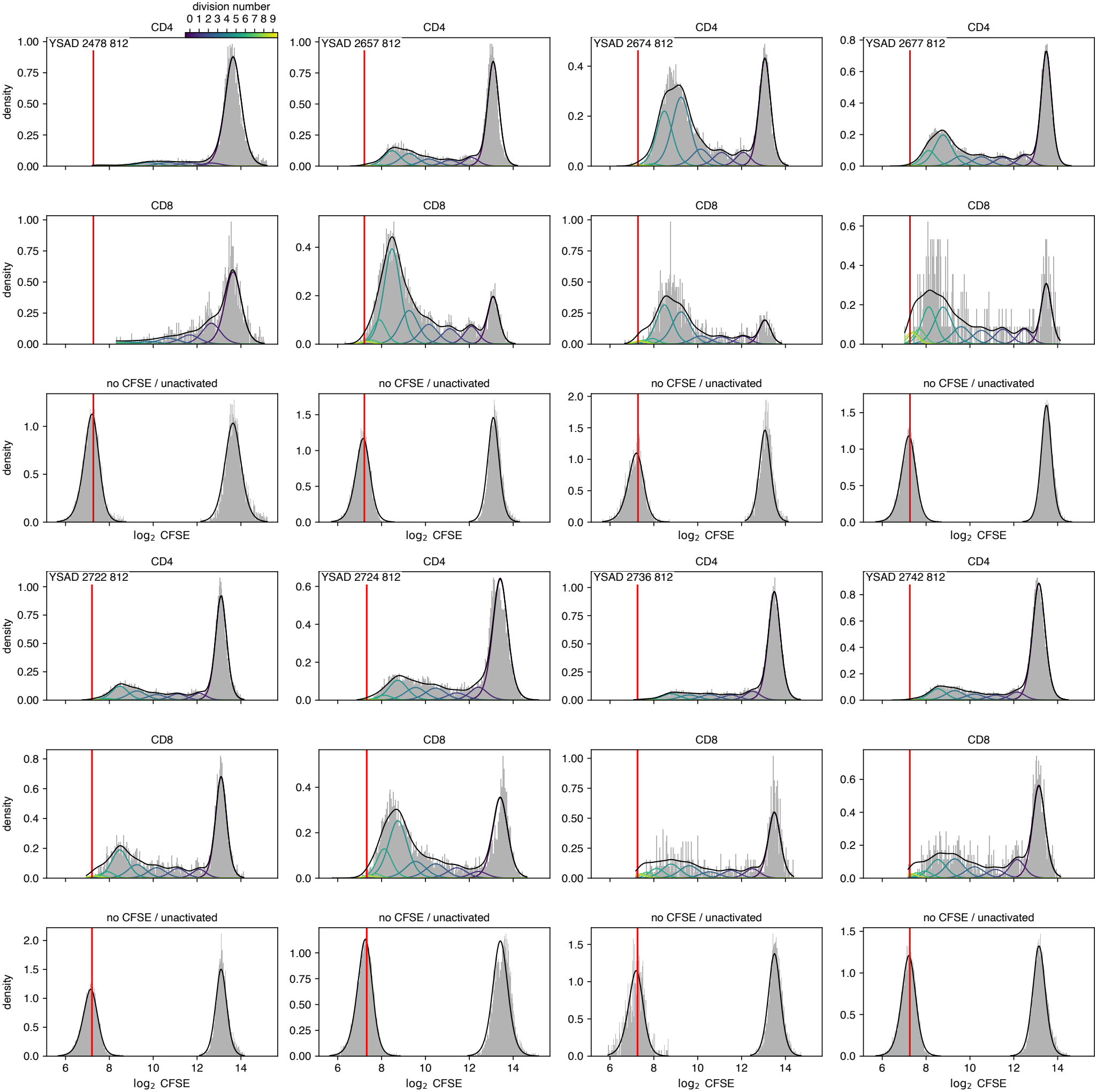
GMM model fits to CFSE panel data. Fits for cohort 812.

**Figure S5:**
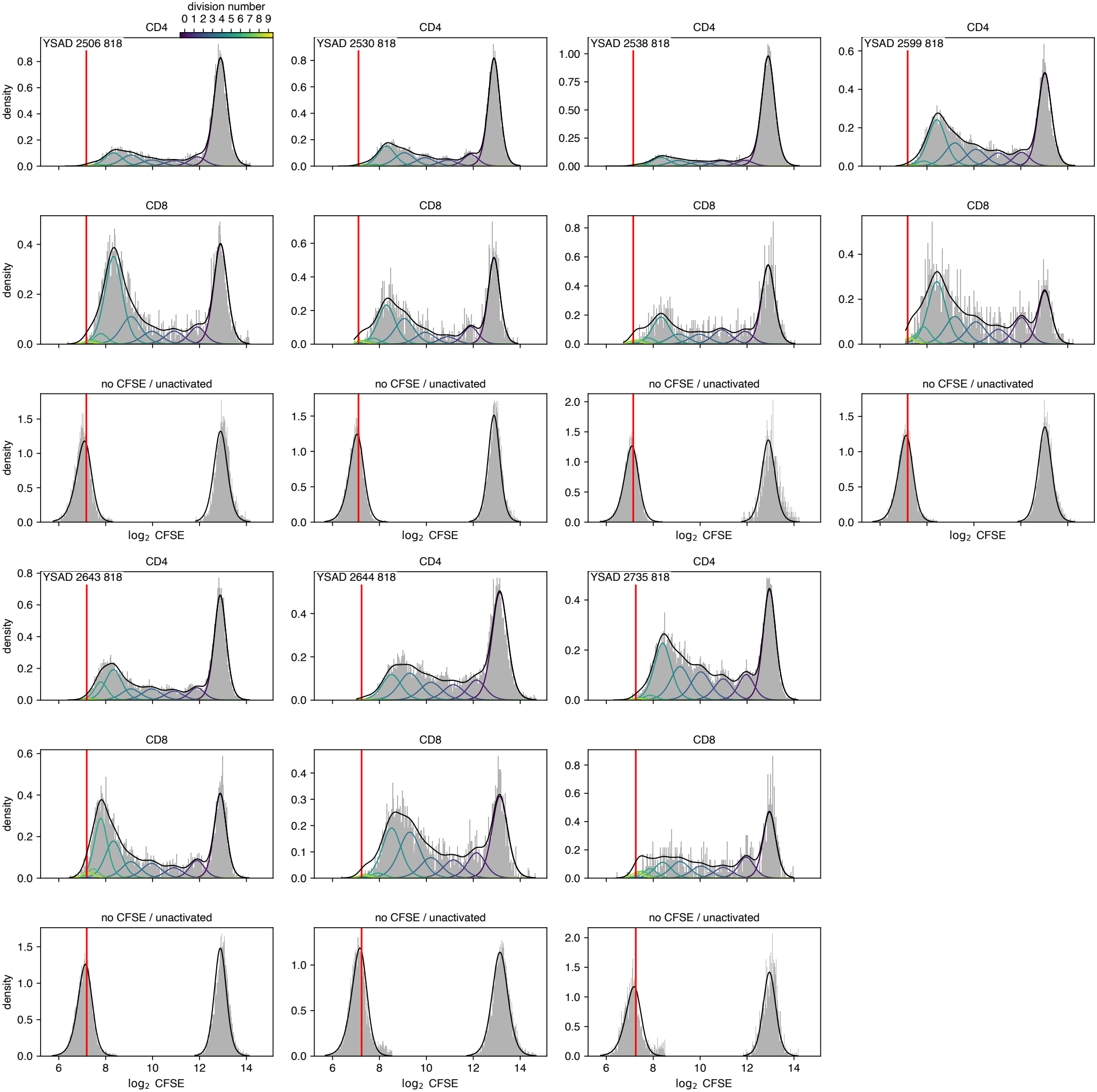
GMM model fits to CFSE panel data. Fits for cohort 818.

**Figure S6:**
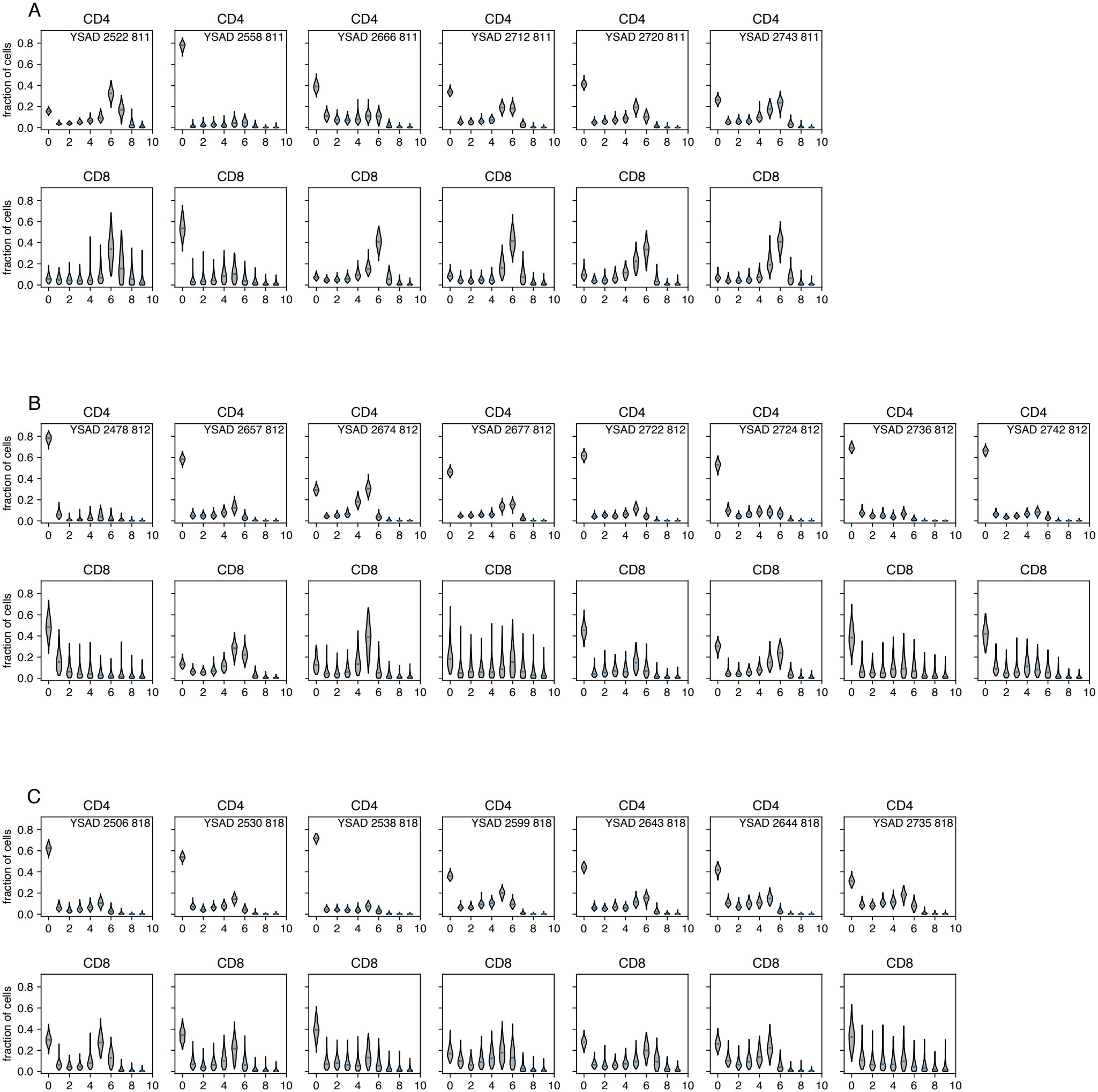
Estimates of division number occupancy for the hierarchical CFSE model. Violin plots show the marginal posterior distribution of *p*_*d*_ for division number *d*. Red markers indicate the posterior median. Top and bottom row show the CD4 and CD8 lineage, respectively. **A**. cohort 811; **B**. cohort 812; **C**. cohort 818.

**Figure S7:**
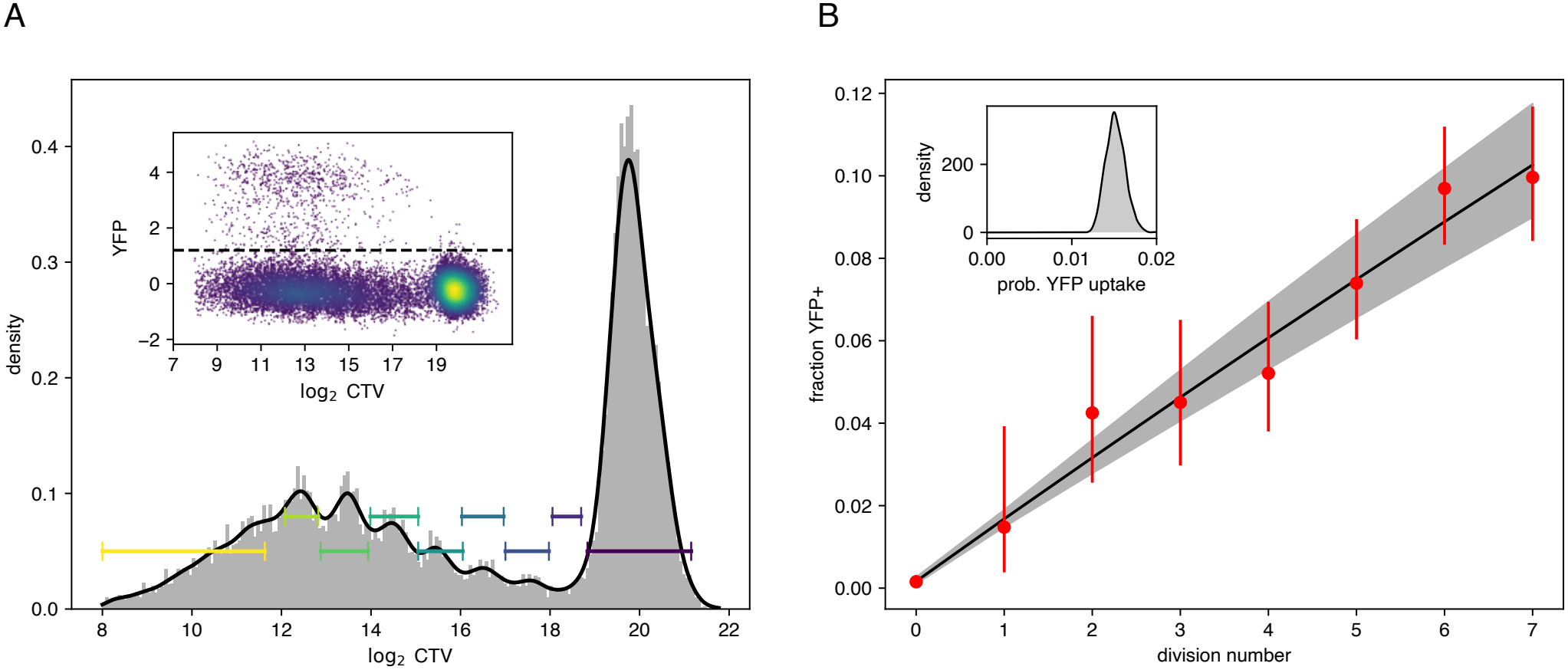
Estimation of YFP uptake probability with manual gating. **A.** CD4 T cells classified into division number classes using manual gating. Gates indicated by coloured intervals. The black curve shows a Gaussian kernel density estimate. **B**. Model fit to YFP^+^ cell counts in each of the division number class. Red bars indicate the 95% binomial CIs for the fraction of cells in each division class.

**Figure S8:**
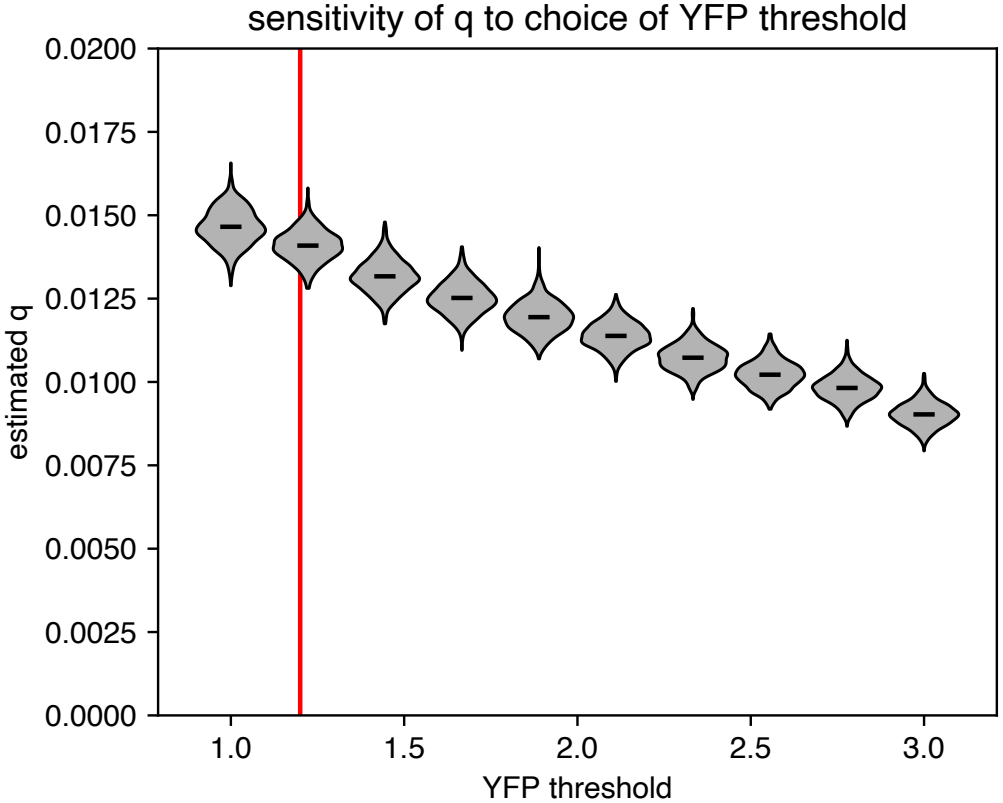
Sensitivity of the estimate of the YFP uptake probability of the YFP threshold. Cells were called YFP positive if their YFP fluorescence exceeded a pre-determined threshold *τ*. For a range of thresholds *τ*, we re-fitted the model (define by Eqn 20) and reported resulting estimates of *q* (violins showing posterior marginal distribution, markers showing posterior mean) as a function of *τ* (x-axis). The red line indicates the threshold used in Fig. 4 and Fig. S7.

**Figure S9:**
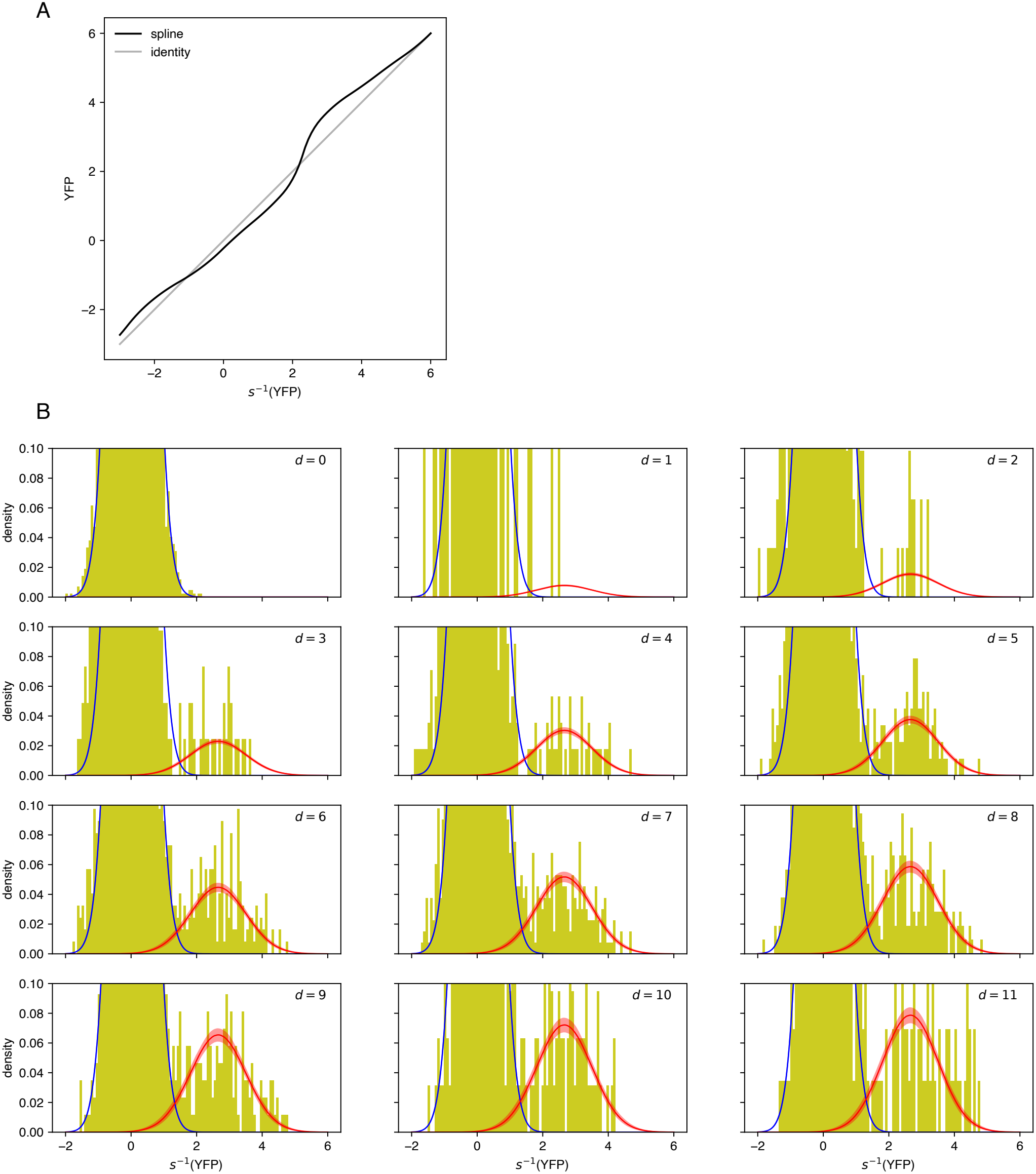
Inferred normalizing flow and division-number stratified GMM fits. **A.** Plot of the inferred spline (black curve) used for the normalizing flow transform in the bivariate GMM for joint CTV and YFP modelling. The gray line shows the identify function. **B**. Division-number stratified, weighted GMM components for the spline-transformed YFP distribution. The division number is shown in the top right of each panel. The blue curve shows the Gaussian density for the YFP-negative component, and the red curve shows the YFP-positive component. Coloured bands show 95% credible envelopes. The vertical axes are clipped to make the YFP-positive components more visible. The yellow histograms were generated by first stochastically assigning cells to division classes using the fitted model, and then using the spline *s*^*−*1^ to map the YFP data to the untransformed scale.

